# Alcohol shifts neural oscillations and spatial representations into rigid states

**DOI:** 10.64898/2026.12.15.774205

**Authors:** Debanjan Chowdhury, Duncan Archibald Allan MacLaren, Beate Throm, Nina Bieber, Magdalene Isabell Schlesiger, Hannah Monyer

## Abstract

Alcohol intoxication, associated with binge-drinking, impairs episodic and spatial memory. These processes are governed by the septo-hippocampal-entorhinal network. During behavior, these regions, along with the medial prefrontal cortex (mPFC), are coupled via rhythmic theta activity that is orchestrated by the medial septum (MS). Here, we found a memory impairing dose of alcohol causes region-dependent reductions in neuronal firing rates that are most pronounced in the medial entorhinal cortex (MEC). Spatially selective cells demonstrate a preferential suppression of out-of-field spikes, resulting in a paradoxical improvement in tuning precision. Similarly, speed-coding fidelity increases across regions. This enhanced tuning with reduced variability is accompanied by more rigid phase locking to the theta cycle, reflecting synchronized, metronome-like firing. At the network level, prolonged theta with reduced frequency and decreased phase variability drives this rigidity. These findings suggest that alcohol impairs memory by causing a shift towards a rigid, hyper-persistent state.

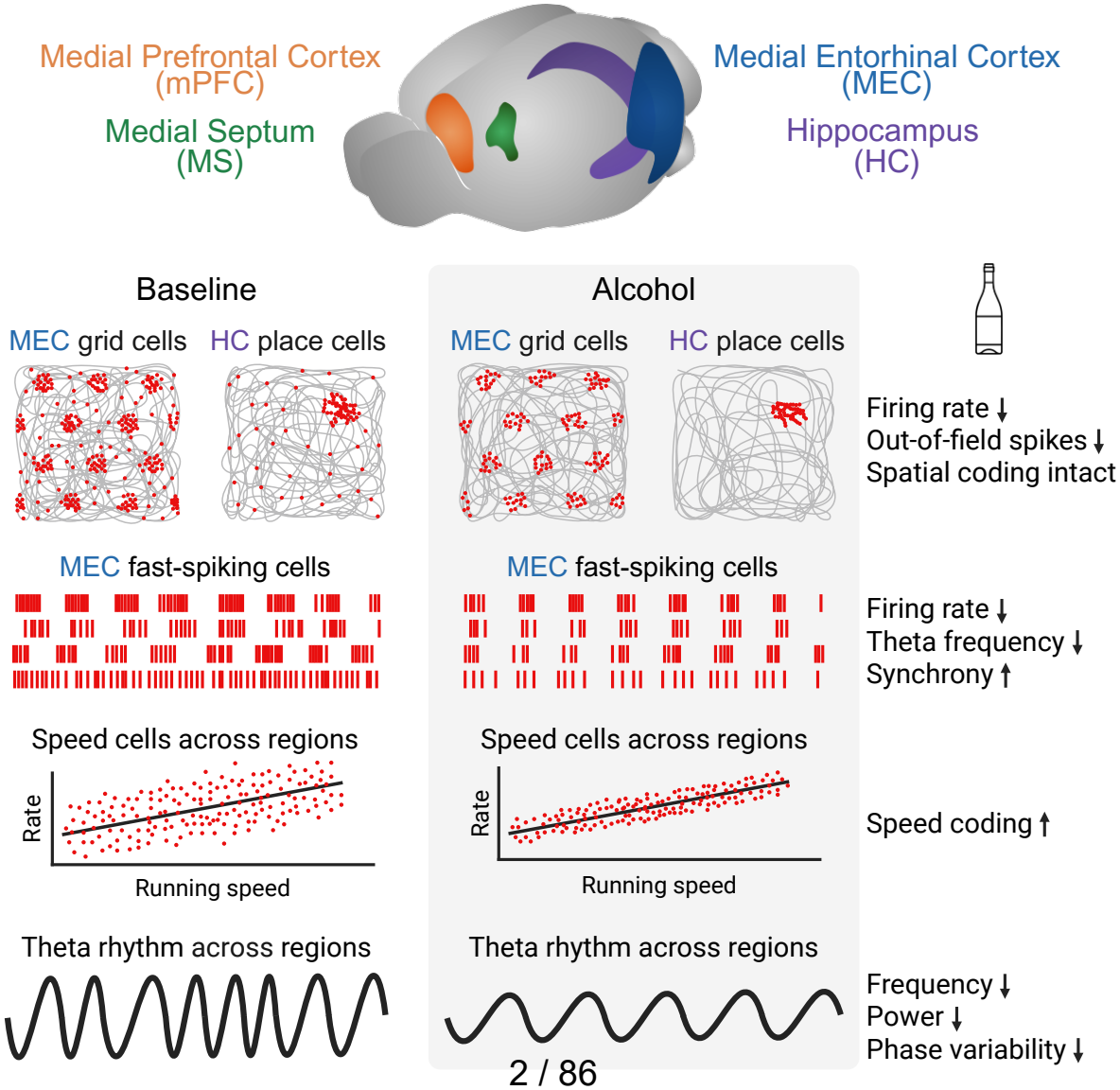

## Introduction

Approximately 2.5 billion people (44% of the global population) drink alcohol regularly. Further, almost a billion people had at least one binge drinking episode in the last month, where they consumed greater than 60 g of alcohol, approximately a bottle of wine, in a single sitting^1^. Such patterns of drinking can cause a range of effects, including profound memory impairments^2^, increased impulsivity^3^, reduced attention^4^, and impaired motor function^5^. For instance, an estimated 40% of college-aged adults who consume alcohol have experienced at least one alcohol-induced amnesia within the last year^6^. Specifically, such a memory impairment entails an episode where the person, once sober, cannot remember some or all events that occurred during the period of drinking. These events can have pronounced consequences, particularly when they include nefarious activity. For example, if the person was the perpetrator or victim of an assault, the amnesia can heighten the prolonged distress^7^. The effects of alcohol on memory are conserved across species. For instance, alcohol impairs episodic memory^8^ and associative encoding^9^ in humans, and spatial and working memory in both rats^10–12^ and mice^13^.

The hippocampus (HC) and the medial entorhinal cortex (MEC) are the hubs for these memory computations. A myriad of spatially selective cells, including hippocampal place cells^14^ and entorhinal grid^15^, border^16^, head direction^17^, and aperiodic spatial^18^ cells, are thought to be the cognitive substrates underlying episodic and spatial memory^19–22^. Furthermore, these cells are in delicate balance with GABAergic interneurons, dynamically updating the internal cognitive map^23,24^. The spiking activity of most of these cells in HC and MEC is embedded within the network-level LFP theta rhythm^25–27^. This rhythm is, in turn, orchestrated by GABAergic projections from the medial septum (MS)^28–30^ and is crucial for spatial memory^31,32^. In addition, the mPFC is part of the extended theta network, and its normal function is essential for memory processes^33,34^.

Acute alcohol reduces the rate and spatial selectivity of place cells^35,36^ and induces a partial reorganization of the hippocampal spatial map^37^. Reduced LFP theta rhythm has also been reported in the HC after alcohol^12,38^, an effect linked to disruption of rhythmic bursting activity in GABAergic cells in the MS^39,40^. The effects of alcohol on different components of the spatial map and the cross-talk between excitatory and inhibitory cells are poorly understood. Furthermore, despite the importance of MEC in spatial memory, how alcohol affects this region remains unknown. Finally, the computational aspects of spatially selective neurons and fast-spiking cells at the cellular level, as well as the network-level properties within the septo-hippocampal-entorhinal regions following acute alcohol intoxication, remain to be elucidated.

Thus, we validated that alcohol at 1.7 g/kg in mice, a dose relevant to binge drinking, causes spatial memory impairment. We then investigated the electrophysiological properties by performing *in vivo* recordings in freely moving mice in the MEC, the CA1 region of the dorsal HC, the MS, and the mPFC. Alcohol induced a slower, more rigid theta rhythm across regions and a prominent reduction in firing rates in the MEC, which was most pronounced in FS interneurons. To our surprise, despite this rate reduction, precision improved across functional cell types. These paradoxical findings prompted us to propose a novel mechanistic hypothesis in which sharpened tuning is worse for computation due to fewer available computational states.

## Results

### Acute alcohol administration at 1.7 g/kg impairs spatial memory and probabilistic reversal learning

To determine an acute alcohol dose that impairs spatial memory, mice were trained on several behavioral tasks and tested following intraperitoneal (IP) alcohol administration. In a long-term spatial memory task^41,42^, alcohol increased the number of errors at doses of 1.0, 1.5, and 2.0 g/kg, but not at 0.5 g/kg (Figure 1A). Similarly, alcohol at 1.7 g/kg impaired performance on a delayed spatial alternation working memory task that depends on intact HC and MEC function^43,44^ (Figure 1B). The same dose also significantly reduced the number of successful reversals in a probabilistic reversal learning task^45^ (Figure 1C), demonstrating impairment in the adaptive switching between response locations following changes in reward delivery probabilities. The finding that 1.7 g/kg of alcohol impairs performance of several spatial memory tasks in mice is consistent with corresponding studies in rats^11,46^ and humans^47^. To better understand the neural correlates underlying alcohol-induced spatial memory impairments, we performed *in vivo* electrophysiological recordings in regions mediating these functions: the medial entorhinal cortex (MEC), the CA1 region of the dorsal hippocampus (HC), the medial septum (MS) (Figure 1D), and the medial prefrontal cortex (mPFC) (Figure 7A) while the animals foraged for food in an open field box (Figure 1E). The locations of the tetrode tips indicate that the recordings were from the correct anatomical regions (see Figure S1). The protocol consisted of a baseline trial (Pre1), followed by a post-injection trial (Post1), with saline or alcohol injected intraperitoneally just before this trial began (Figure 1F). The alcohol session was always followed by a rest day to ensure that the effects of alcohol had worn off. At the population level, alcohol reduced the firing rate across all three regions, with the MEC showing the greatest reduction (Figure 1G), as tested with a speed-adjusted robust linear mixed-effects model (Full model details are in Table S1, tab “Figure1”).

**Figure 1.**
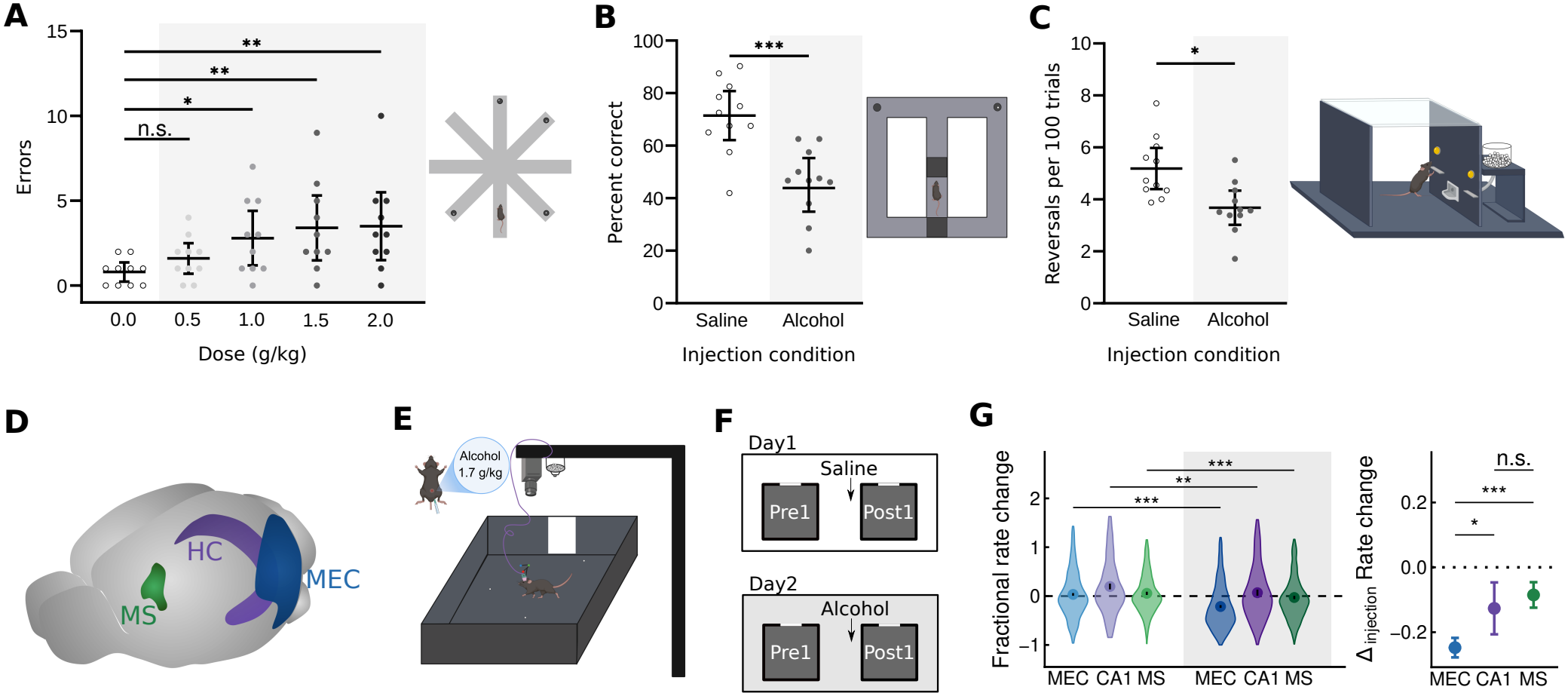
Alcohol impairs spatial memory and reduces neuronal firing rates in MEC to a greater extent than in CA1 or the MS. **(A)** Eight-arm radial maze performance. Mice (n = 10) were trained on an eight-arm radial maze with food rewards in four arms and tested after reaching the criterion (<1 error/trial). Alcohol administration significantly increased errors at doses of 1.0, 1.5, and 2.0 g/kg compared with saline (mixed-effects model with Dunnett’s multiple-comparisons test; 0.0 vs 0.5 p = 0.6322; 0.0 vs 1.0 p = 0.0285; 0.0 vs 1.5 p = 0.0032; 0.0 vs 2.0 p = 0.0022). **(B)** Continuous spatial alternation on a figure-eight maze. Mice (n = 11) were trained on a continuous alternation task with a 10 s delay imposed on the stem between laps. After reaching the criterion (>75% accuracy), mice were tested following i.p. injection of saline or alcohol (1.7 g/kg). Alcohol significantly reduced spatial alternation accuracy compared with saline (paired t-test, t(10) = 7.849, p < 0.001, d = 2.37). **(C)** Probabilistic reversal-learning performance. Mice (n = 11) were trained to discriminate between a high-value lever (80% reward probability) and a low-value lever (20% reward probability), with reward contingencies reversed after eight consecutive responses on the high-value lever. Trained mice preferentially responded on the high-value lever regardless of location. Alcohol administration (1.7 g/kg) significantly reduced the number of contingency reversals completed per 100 trials relative to saline (paired t-test, t(10) = 2.881, p = 0.0164, d = 0.87). **(D)** Schematic of the mouse brain showing regions where in vivo tetrode recordings were performed (MEC, blue; HC, violet; MS, green). **(E)** Recordings were performed during random foraging sessions in an open field. **(F)** Each recording day consisted of a baseline session (Pre1) and a post-treatment session (Post1) after i.p. injection of either saline or 1.7 g/kg alcohol. **(G)** Region-wide firing rate decreases after alcohol relative to saline (Fractional_rate_change ∼ injection*region + speed_change*region + (1|mouseID)) in MEC (β = −0.25, 95% CI [−0.28, −0.22], p < 0.001), CA1 (β = −0.13, 95% CI [−0.21, −0.05], p = 0.002) and MS (β = −0.09, 95% CI [−0.12, −0.05], p < 0.001) (left). Strongest alcohol effect is seen in MEC compared to CA1 (β = −0.12, 95% CI [−0.21, −0.04], p = 0.015) and MS (β = −0.16, 95% CI [−0.21, −0.11], p < 0.001), with no difference between CA1 and MS (β = −0.04, 95% CI [−0.13, 0.05], p = 0.633) (right). Sample sizes (saline/alcohol neurons; N mice): MEC: 2423/2262 (N=27), CA1: 376/328 (N=13), MS: 1429/1319 (N=13). Lines on behavioral graphs show group means ± 95% confidence interval (CI); circles represent individual mice. Violin plots show distributions of fractional change, defined as (Post1–Pre1)/Pre1, for saline (light) and alcohol (dark), excluding outliers. MEC: blue; CA1: violet; MS: green. Gray background indicates alcohol sessions. Solid dots show estimated marginal means (EMM); vertical lines on top denote 95% CI. *p < 0.05, **p < 0.01, ***p < 0.001; n.s., not significant. We used a robust linear mixed-effects model to analyze population-level firing rates. See also Figures S1 and S2.

### Alcohol reduces the rate of spatially selective cells in MEC and CA1 without impairing tuning properties or stability, resulting in sharpened fields

To identify potential candidates for alcohol-induced spatial memory impairments, we first investigated spatially tuned cells in the MEC and the HC. We began with grid cells, which tessellate the environment in a periodic “grid-like” pattern^15^. They are essential for tracking an animal’s position in space^48^ and for estimating distance^49^. Alcohol reduced the firing rate (Figure 2A1, see also Figure S3A1) without altering the location of firing fields, as illustrated by rate maps and spike-on-path plots (Figure 2A, left). Both the grid score (Figure 2A2) and grid cell within-trial stability (Figure 2A3) were also unaffected. We probed the geometrical features, and both grid spacing (Figure 2A4) and grid orientation (Figure 2A5) remained unaffected. We also investigated grid field properties and found no differences in grid field location, as quantified by center of mass (COM) (Figure 2A6), average grid field area (Figure 2A7), or number of fields (Figure S3A2). Finally, to test whether spikes are preferentially eliminated inside or outside the fields, or whether suppression is non-selective, we investigated the in-field-to-out-field ratio and found reduced out-field firing (Figure 2A8; a direct comparison of the reduction in the out-field vs in-field rate is shown in Figure S3A3). We next investigated border cells (Figure 2B, left), which represent the geometry of the environment, support hippocampal place cells, and help grid cells correct accumulated errors^16,50^. Alcohol reduced their firing rate (Figure 2B1, see also Figure S3B1). Functionally, the border score was unaffected (Figure 2B2), but map stability increased following alcohol (Figure 2B3). Border field properties remained intact: no change in the number of border fields (Figure S3B2), border COM (Figure S3B3), or field area (Figure S3B4). Border cells also exhibited an increase in the in-field-to-out-field ratio, indicating reduced out-of-field firing (Figure 2B4, see also Figure S3B5). Head direction (HD) cells provide allocentric directional information to the brain^51^. Alcohol reduced the firing rate (Figure 2C1, see also Figure S3C1), as is also apparent from the HD tuning curve examples (Figure 2C, left). Notably, the HD score increased following alcohol injection (Figure 2C2), without affecting head-direction stability (Figure 2C3) or preferred direction of firing (Figure S3C2). Furthermore, more spikes were lost at the periphery than at the peak of the tuning curve (Figure 2C4, see also Figure S3C3). MEC also hosts many aperiodic spatial cells (Figure 2D, left), which have stable but diffuse firing fields^52^. Alcohol also reduced their firing rate (Figure 2D1, see also Figure S3D1). We found an increase in the information score (Figure 2D2) with no change in the stability of the firing fields (Figure 2D3). Further, there was no change in the number of fields (Figure S3D2), their COM (Figure S3D3), or their field area (Figure S3D4). Consistent with other cell types, the out-of-field spikes were suppressed more than the in-field spikes, increasing the in-field-to-out-of-field ratio (Figure 2D4, see also Figure S3D5). Finally, we investigated hippocampal place cells (Figure 2E, left) in the CA1 region of the dorsal HC, which codes for the animal’s location^14^. We found a reduction in the firing rate (Figure 2E1); however, only a trend was observed in fractional rate change (see Figure S3E1). Both the information score (Figure 2E2) and the within-trial map stability (Figure 2E3) remained unaffected after alcohol injection. The number of fields (Figure S3E2), field COM (Figure S3E3), and field area (Figure S3E4) remained unchanged. As with spatially selective cells in the MEC, out-of-field spikes decreased more than in-field spikes (Figure S3E5), even though the in-field-to-out-field ratio showed only a trend toward increasing (Figure 2E4). All metrics were analyzed using a robust linear mixed-effects model, controlling for relevant covariates. Specifically, speed was used for all metrics; rate and spatial coverage for tuning scores, map stability, grid spacing, and grid orientation; only spatial coverage for grid field area and in-field-to-out-of-field ratio; and traversals through the field for grid field center of mass (Full model details are in Table S1, tab “Figure2”). Thus, while subtle differences exist in how each spatially tuned cell type responds to alcohol, all cell types consistently exhibit reduced firing rates, greater suppression of out-of-field firing relative to in-field firing, and, paradoxically, preserved or even improved tuning and representational stability.

**Figure 2.**
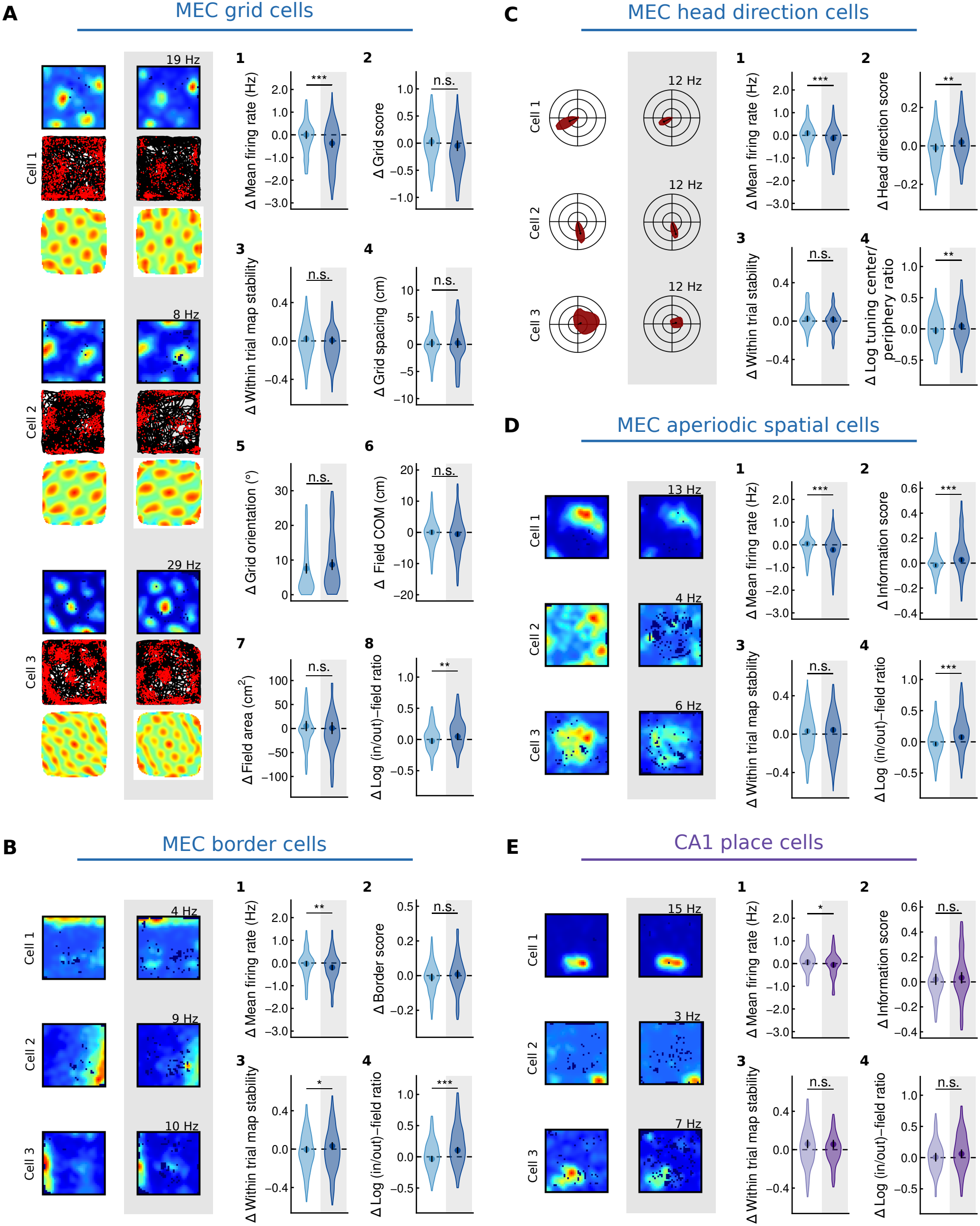
Alcohol reduces firing rates across spatial cell types while tuning properties remain intact, and precision is increased. **(A)–(E)** Example rate maps of entorhinal grid (**A**), border (**B**), aperiodic spatial (**D**), and CA1 place (**E**) cells, and head direction tuning curves (**C**) during alcohol sessions. Pre1 (left) and Post1 (right) rate maps (top) are scaled to peak firing rate across trials (indicated above each Post1 map); the gray background indicates post-alcohol administration. Spike-on-path (middle) and spatial autocorrelation (bottom) plots are shown for grid cells (**A**). Rate maps: navy, inactive; red, peak firing. Spike-on-path: black lines, trajectory; red dots, spikes. Spatial autocorrelation plot: red: maximum overlap; blue: minimum overlap. Head direction plots: red, circular density; black arrow, mean vector length; the concentric rings depict a firing rate increase of 5 Hz. **(A1)–(E1)** Mean firing rate decreases after alcohol relative to saline (MFR ∼ trial*injection + speed + (1|mouseID) + (1|uniqueID)): grid (**A1:** β = −0.37, 95% CI [−0.54, −0.21], p < 0.001), border (**B1:** β = −0.16, 95% CI [−0.28, −0.05], p = 0.004), head direction (**C1:** β = −0.22, 95% CI [−0.33, −0.11], p < 0.001), aperiodic spatial (**D1:** β = −0.27, 95% CI [−0.34, −0.20], p < 0.001), and place (**E1:** β = −0.12, 95% CI [−0.22, −0.01], p = 0.034). **(A2)–(E2)** Spatial tuning (Score ∼ trial*injection + MFR + spatial coverage + speed + (1|mouseID) + (1|uniqueID)). Grid score is not affected (**A2:** β = −0.07, 95% CI [−0.16, 0.01], p = 0.083); border score also remains unchanged (**B2:** β = 0.02, 95% CI [−0.01, 0.05], p = 0.117); head direction score^↡^ increases (**C2:** β = 0.03, 95% CI [0.01, 0.05], p = 0.003). Information score increases in aperiodic spatial cells (**D2:** β = 0.04, 95% CI [0.03, 0.06], p < 0.001) but not in place cells (**E2:** β = 0.01, 95% CI [−0.03, 0.05], p = 0.519).^↡^Excluding spatial coverage as a covariate. **(A3)–(E3)** Within trial map stability (Stability ∼ trial*injection + MFR + spatial coverage + speed + (1|mouseID) + (1|uniqueID)) is unchanged for grid (**A3:** β = −0.02, 95% CI [−0.05, 0.02], p = 0.356), head direction^↡^ (**C3:** β = −0.01, 95% CI [−0.04, 0.02], p = 0.610), aperiodic spatial (**D3:** β = 0.01, 95% CI [−0.01, 0.04], p = 0.327), and place cells (**E3:** β = −0.00, 95% CI [−0.04, 0.04], p =0.859), but increases for border cells (**B3:** β = 0.04, 95% CI [0.00, 0.07], p = 0.041). ^↡^Excluding spatial coverage as a covariate. **(A4)–(A7)** Grid geometry and field properties (**A4:** Grid_spacing ∼ trial*injection + MFR + spatial coverage + speed + (1|mouseID) + (1|uniqueID); **A5:** Grid_orientation_change ∼ injection + MFR change + spatial coverage change + speed change + (1|mouseID); **A6:** Grid_field_COM (center of mass) ∼ trial*injection + field_traversals + speed + (1|fieldID); **A7:** Grid_field_area ∼ trial*injection + spatial coverage + speed + (1|mouseID) + (1|uniqueID)) remain unchanged: spacing (β = 0.02, 95% CI [−0.73, 0.77], p = 0.966), orientation (β = 1.10, 95% CI [−0.44, 2.64], p = 0.162), center of mass (β = −0.59, 95% CI [−1.28, 0.09], p = 0.090) and field area (β = −4.28, 95% CI [−15.35, 6.79], p = 0.448). **(A8), (B4)–(E4)** In-field/out-of-field firing ratio (Log ratio ∼ trial*injection + spatial coverage + speed + (1|mouseID) + (1|uniqueID)) increases across cell types in MEC: grid (**A8:** β = 0.07, 95% CI [0.02, 0.12], p = 0.003), border (**B4:** β = 0.14, 95% CI [0.09, 0.18], p < 0.001), head direction^↡^ (**C4:** β = 0.07, 95% CI [0.02, 0.12], p = 0.006), aperiodic spatial (**D4:** β = 0.11, 95% CI [0.08, 0.14], p < 0.001), but not in CA1 place cells (**E4:** β = 0.05, 95% CI [−0.01, 0.11], p =0.080). ^↡^excluding spatial coverage as a covariate. Violin plots show Post1–Pre1 distributions for saline (light) and alcohol (dark), excluding outliers. MEC: blue; CA1: violet. Gray background indicates alcohol sessions. Solid dots show EMM; vertical lines on top denote 95% CI. *p < 0.05, **p < 0.01, ***p < 0.001; n.s., not significant. We used robust linear mixed-effects models throughout. Sample sizes (saline/alcohol neurons; N mice): grid 256/203 (N = 21), border 365/313 (N = 24), head direction 248/215 (N = 20), aperiodic spatial 718/598 (N = 25), place 227/174 (N = 12). Field-COM analysis: 875/648 fields (N = 19 mice). See also Figure S3.

### Alcohol suppresses fast-spiking cell activity in MEC, decreases cellular theta frequency, and increases theta phase-locking across septo-hippocampal-entorhinal regions

GABAergic neurons precisely modulate the activity of spatially selective cells^41,53–55^. Therefore, we next investigated FS cell activity in the MEC and HC following alcohol administration. We also examined the MS, which orchestrates theta activity in the MEC and HC via long-range GABAergic projections that target GABAergic neurons^28,29,41^. The firing rate of FS cells was selectively reduced in the MEC but not in CA1 or the MS, as measured using a speed-controlled robust LME (Figure 3A-D, see also Figure S4A). Further, the reduction in MEC FS cell firing rate appears stable across recording sessions (Figure S4B) and is independent of speed differences (Figure S4C). A proportion of FS cells in MEC, HC, and MS are known to be theta-rhythmic^27,56,57^, which we investigated next. To do so, we computed the power spectrum of the instantaneous firing rate and applied the FOOOF (fitting oscillation and one-over-f) algorithm^58^ to isolate the rhythmic component (Figure 3E). Among the FS cells, 74.1% in MEC, 42.5% in CA1, and 63.7% in MS were classified as theta rhythmic (Figure 3F). In contrast to the suppression of the firing rate, which was most severe in MEC, the reduction in theta frequency of cellular oscillations was observed across the entire septo-hippocampal-entorhinal circuit to a similar extent (Figure 3G-I). Notably, this reduction in theta frequency was accompanied by a decrease in the bandwidth of the theta peak (Figure 3J), suggesting reduced variability in the rhythmic firing of FS cells. Finally, the theta peak amplitude increased in MEC and CA1 but not in MS theta-rhythmic FS cells (Figure 3K). We also investigated non-FS cells in these regions. Within non-FS cells, 30.8% in MEC, 20.5% in CA1, and 12.4% in MS were classified as theta-rhythmic cells (Figure S5A). Across all regions, theta-rhythmic frequency decreased to a similar extent (Figure S5B, C). Neurons in the MEC and the CA1 region of the HC preferentially fire during specific phases of the ongoing theta rhythm^25,26,59–62^ illustrated in Figure 3L. Furthermore, a proportion of MS neurons are phase-locked to the theta and supra-theta rhythms in the HC^63,64^. We therefore examined how alcohol affects theta phase-locking in FS cells, in the presence of slower theta-rhythmic firing of FS neurons. Within the FS cells, 98% in MEC, 79.6% in CA1, and 94.9% in MS were phase-locked to the theta rhythm (Figure 3M). Alcohol sharpened the tuning of phase-locked FS cells to the theta rhythm in the septo-hippocampal-entorhinal regions (Figure 3N, O). The increase in phase-locking in the FS cells was greatest in MEC, followed by HC, and least in MS (Figure 3O bottom). The mean circular theta phase decreased across FS cells in the three regions, with MEC showing the smallest difference and CA1 and MS the largest (Figure S4D). We also examined theta phase-locking in spatially selective cells in MEC and CA1. Alcohol increased the mean vector length across all these cells (Figure S5D-H, left). The mean circular phase remained unaffected in all spatially selective cells except MEC border cells and HC place cells; both cell types showed a decrease in their preferred theta phase. (Figure S5D-H, right). These analyses were performed using a robust LME model. Both the mean vector length and mean circular phase analyses included speed and number of spikes within the theta cycle as covariates, with the latter also including vector length (Table S1, tab “FigureS4 and S5”). Thus, alcohol changes the theta rhythmic properties of FS cells beyond what can be explained by rate and speed alone (since these were included as covariates in the robust LME model (Table S1, tab “Figure3”)), suggesting a similar rigidification of theta rhythmic firing across septo-hippocampal-entorhinal regions despite differential changes in rate. Further, this aligns with the observation that phase-locking to the theta rhythm also increased in the FS cells across all the regions.

**Figure 3.**
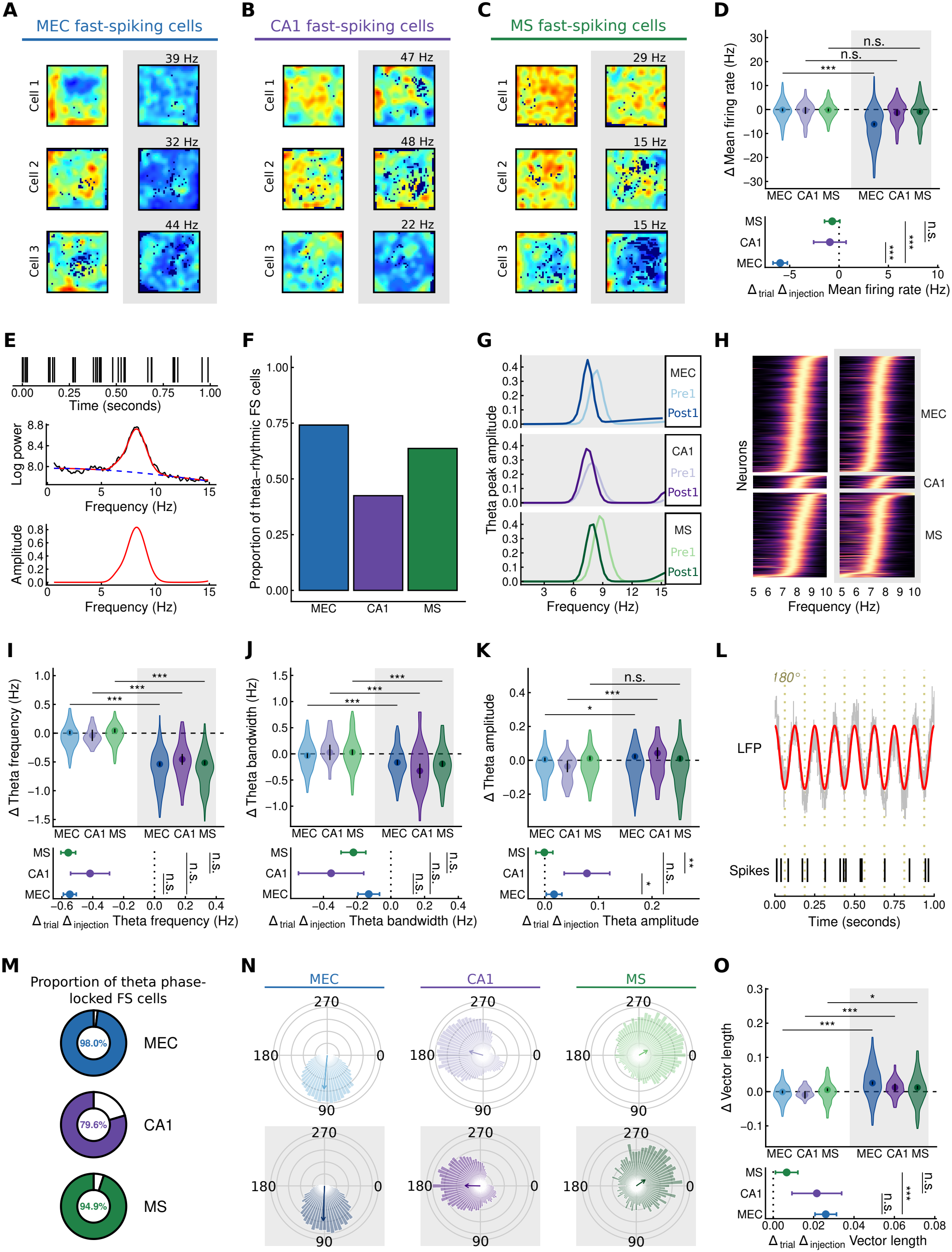
Alcohol selectively suppresses MEC fast-spiking activity, slows theta rhythmicity, and enhances theta phase locking across the septo-hippocampal-entorhinal circuit. **(A)–(C)** Example rate maps of fast-spiking cells in MEC (**A**), CA1 (**B**), and MS (**C**) during alcohol sessions. Pre1 (left) and Post1 (right) maps are scaled to the peak firing rate across trials (indicated above each Post1 map). Gray background indicates alcohol administration. Rate maps: navy, inactive; red, peak firing. **(D)** Mean firing rate of fast-spiking cells decreases after alcohol relative to saline (MFR ∼ trial*injection*region + speed*region + (1|mouseID) + (1|uniqueID)) in MEC (β = −5.97, 95% CI [−6.70, −5.24], p < 0.001), but not in CA1 (β = −0.93, 95% CI [−2.58, 0.71], p = 0.267) or MS (β = −0.69, 95% CI [−1.47, 0.08], p = 0.081) (top). The strongest alcohol effect is seen in MEC compared to CA1 (β = −5.04, 95% CI [−7.19, −2.88], p < 0.001) and MS (β = −5.27, 95% CI [−6.55, −4.00], p < 0.001), with no difference between CA1 and MS (β = −0.24, 95% CI [−2.41, 1.94], p = 0.964) (bottom). Sample sizes (saline/alcohol neurons; N mice): MEC: 460/476 (N=26), CA1: 93/93 (N=12), MS: 426/405 (N=13). **(E)** Example spike raster for 1 s from a representative neuron (top). Fourier transform of its instantaneous firing rate across the full trial (black), decomposed with the FOOOF algorithm into periodic (red) and aperiodic (blue dashed) components (middle). Removing the aperiodic background yields a flattened spectrum highlighting the theta peak (bottom). **(F)** Proportion of theta rhythmic fast-spiking cells across regions. **(G)** Example flattened spectra from MEC, CA1, and MS from alcohol sessions. Light and dark traces show Pre1 and Post1 spectra, respectively, overlaid within each region. **(H)** Sorted heat map of theta rhythmic FS neurons across regions before and after alcohol administration. Each row shows the flattened spectrum of a neuron in a given trial. Spectra are normalized to a peak power of 1 to visualize shifts in theta peak frequency. Gray background indicates alcohol injection. Black, no power; yellow, peak power. **(I)** Theta rhythmic frequency decreases after alcohol relative to saline across regions: MEC (β = −0.55, 95% CI [−0.59, −0.51], p < 0.001), CA1 (β = −0.42, 95% CI [−0.54, −0.29], p < 0.001), and MS (β = −0.56, 95% CI [−0.61, −0.51], p < 0.001) (top). Theta frequency reduction following alcohol is similar across regions: MEC vs CA1 (β = −0.13, 95% CI [−0.29, 0.03], p = 0.128), MEC vs MS (β = 0.01, 95% CI [−0.07, 0.09], p = 0.949), CA1 vs MS (β = 0.14, 95% CI [−0.02, 0.30], p = 0.100) (bottom). **(J)** Theta frequency bandwidth decreases after alcohol relative to saline: MEC (β = −0.13, 95% CI [−0.20, −0.07], p < 0.001), CA1 (β = −0.35, 95% CI [−0.55, −0.16], p < 0.001), and MS (β = −0.22, 95% CI [−0.30, −0.15], p < 0.001) (top). Bandwidth reduction is similar across regions: MEC vs CA1 (β = 0.22, 95% CI [−0.02, 0.47], p = 0.081), MEC vs MS (β = 0.09, 95% CI [−0.03, 0.21], p = 0.161), CA1 vs MS (β = −0.13, 95% CI [−0.38, 0.11], p = 0.421) (bottom). **(K)** Theta peak amplitude increases after alcohol relative to saline in MEC (β = 0.02, 95% CI [0.00, 0.03], p = 0.020) and CA1 (β = 0.08, 95% CI [0.04, 0.12], p < 0.001), but not in MS (β = 0.00, 95% CI [−0.02, 0.02], p = 0.924) (top). CA1 theta rhythmic FS cells exhibit a larger increase compared to MEC (β = −0.06, 95% CI [−0.12, −0.01], p = 0.020) and MS (β = 0.08, 95% CI [0.03, 0.13], p = 0.002), whereas MEC and MS do not differ (β = 0.02, 95% CI [−0.01, 0.04], p = 0.226) (bottom). **(L)** Illustration of theta phase locking using a schematic illustration. The theta filtered signal (red) is overlaid on the raw LFP trace (gray), and dotted lines (khaki) mark the trough (180°) of each theta cycle. Directly below the LFP is the spike raster plot of a representative cell. Most spikes occur near the trough of the theta cycle, indicating phase-locking to the trough. **(M)** Proportion of theta phase-locked FS cells. **(N)** Example theta phase-locking polar plots for MEC (left), CA1 (middle), and MS (right) FS cells during alcohol sessions. Arrow length indicates mean vector length. Pre1 (light) and Post1 (dark) are shown; gray shading denotes post-injection periods. **(O)** Mean vector length increases in FS neurons across regions (Vector_length ∼ trial*injection*region + number_of_spikes_within_cycle*region + speed*region + (1|mouseID) + (1|uniqueID)): MEC (β = 0.026, 95% CI [0.021, 0.031], p < 0.001), CA1 (β = 0.022, 95% CI [0.009, 0.034], p < 0.001), and MS (β = 0.007, 95% CI [0.001, 0.012], p = 0.019) (top). The effect is strongest in MEC, differing from MS (β = 0.019, 95% CI [0.010, 0.028], p < 0.001) but not CA1 (β = 0.004, 95% CI [−0.012, 0.020], p = 0.794); CA1 and MS do not differ (β = 0.015, 95% CI [−0.001, 0.031], p = 0.077) (bottom). Violin plots show Post1–Pre1 distributions for saline (light) and alcohol (dark), excluding outliers. MEC: blue; CA1: violet; MS: green. Gray background indicates alcohol sessions. Solid dots show EMM; vertical lines on top denote 95% CI. *p < 0.05, **p < 0.01, ***p < 0.001; n.s., not significant. We used robust linear mixed-effects models throughout. Theta rhythmicity models (**I**)**–**(**K**) were of the form: variable∼ trial*injection*region + MFR*region + speed*region + (1|mouseID) + (1|uniqueID). Sample sizes for theta rhythmicity analysis (saline/alcohol neurons; N mice): MEC: 316/290 (N=22), CA1: 30/36 (N=10), MS: 243/211 (N=12); theta phase-locking analysis: MEC: 456/467 (N = 26), CA1: 77/77 (N = 12), MS: 415/385 (N = 13). See also Figures S4 and S5.

### Alcohol increases ordered LFP dynamics, reshaping the spectral dynamics and their relation to speed in the MEC and the HC

The reduction in cellular theta frequency in FS cells and the increase in theta phase-locking prompted us to investigate macroscopic properties in MEC and HC networks, given the importance of the theta rhythm in spatial memory^31,32,60,65^. To this end, we computed two distinct entropic measures to assess the predictability of LFP activity in the temporal and frequency domains. We first examined the diversity of patterns in the LFP time series to evaluate the predictability of fast-timescale LFP activity using weighted permutation entropy (WPE)^66–68^ (Figure 4A). Alcohol decreases the WPE. This reduction was greater in MEC compared to CA1 (Figure 4B). We further computed spectral Shannon entropy (SSE) to investigate the distribution of power across frequencies in the LFP (0.5-150 Hz)^69–71^. Alcohol decreases SSE, making the power spectrum “more peaked” (Figure 4C-D), with MEC showing a greater reduction in SSE than CA1. Thus, in both the temporal and frequency domains, we found evidence of reduced signal complexity. To investigate potential reasons for the LFP becoming more ordered, we performed FOOOF analysis to isolate the aperiodic (1/f) and periodic components^58^. The aperiodic exponent reflects the excitation-inhibition balance, with steeper slopes indicating enhanced inhibition^72–75^. Alcohol steepens the aperiodic exponent, with greater steepening in MEC than in CA1 (Figure 4E). On the rhythmic front, both theta frequency and power decrease across the MEC and CA1 regions of the HC following alcohol administration, as is also evident in the spectrogram examples (Figure 4F-H). This result is consistent with previous reports from the hippocampus^12,38^. While the theta frequency decreases to a similar extent in both regions, the reduction in theta power was greater in MEC than in CA1 (Figure 4G, H). Further, the effects of alcohol on theta frequency, power, and aperiodic exponent are seen reliably across recording sessions in both MEC and CA1 (Figure S6A-C). Both components of the theta rhythm, frequency and power, correlate with running speed^76–78^. So, we next examined how alcohol affects the dynamic modulation of LFP components as a function of speed, focusing on theta frequency, theta power, and the aperiodic exponent. We computed instantaneous theta frequency, power, and the aperiodic exponent using the FOOOF algorithm on spectrogram time bins. Consistent with the full trial results, alcohol reduces the theta-frequency speed intercept in both MEC and CA1 (Figure 4I, J), with the CA1 intercept decreasing more than in MEC. The theta frequency-speed slope and absolute correlation were reduced in MEC but not in CA1 (Figure 4I, J, K). Likewise, the theta power-speed intercept decreases following alcohol (Figure 4L, M), and this reduction was greater in MEC than in CA1. Strikingly, in contrast to the frequency-speed relation, the theta power-speed slope and absolute correlation increase following alcohol (Figure 4L, M, N), and to a similar extent across both regions. Finally, the aperiodic exponent-speed intercept increases following alcohol (Figure 4O, P), with the effect greater in MEC compared to CA1, mimicking the full-trial results. The aperiodic exponent-speed slope becomes more negative, and the strength of this correlation increases following alcohol in both regions (Figure 4O, P, Q). These analyses were performed using a speed-controlled robust LME model (see Table S1, tab “Figure4” for more details). Thus, consistent with the cellular-level results, we observe more predictable LFP-level activity, driven by enhanced inhibition relative to excitation, and reduced theta rhythm following alcohol administration. Moreover, while the theta frequency relation with speed reduces (in MEC) or remains unaffected (in HC), the power components, both theta power and aperiodic slope, demonstrated an enhanced speed relation following alcohol across MEC and CA1.

**Figure 4.**
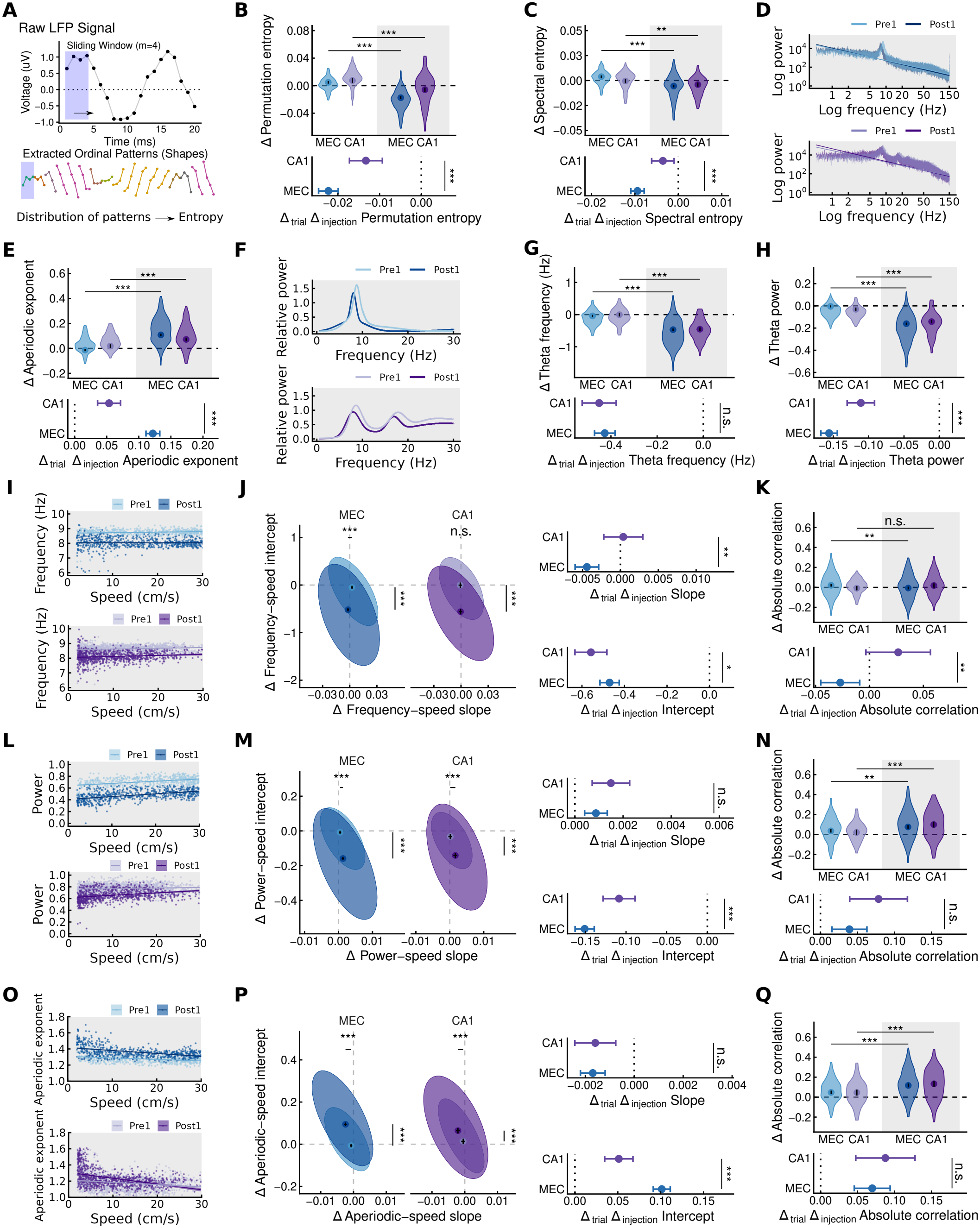
Alcohol reduces neural signal complexity and theta rhythm, while increasing the aperiodic activity and altering the speed-modulation of spectral features. **(A)** Schematic for the concept of permutation entropy. An example LFP trace illustrates the method: a sliding window (blue) captures ordinal patterns (each pattern represented by a unique color), and their distribution defines permutation entropy. **(B)** Weighted permutation entropy decreases after alcohol compared with saline in MEC (β = −0.022, 95% CI [−0.025, −0.020], p < 0.001) and CA1 (β = −0.013, 95% CI [−0.017, −0.009], p < 0.001), with a larger reduction in MEC (β = −0.009, 95% CI [−0.014, −0.005], p < 0.001). **(C)** Spectral entropy decreases following alcohol in MEC (β = −0.009, 95% CI [−0.011, −0.008], p < 0.001) and CA1 (β = −0.004, 95% CI [−0.006, −0.001], p = 0.007), with a larger reduction in MEC (β = −0.006, 95% CI [−0.009, −0.003], p < 0.001). **(D)** Example LFP power spectra from MEC (top) and CA1 (bottom) plotted in log–log space with FOOOF-derived aperiodic fits. Pre1 (lighter shade) and Post1 (darker shade) spectra are overlaid for an alcohol session. Solid lines indicate the aperiodic component (Pre1: light; Post1: dark). **(E)** The aperiodic exponent increases after alcohol in MEC (β = 0.12, 95% CI [0.11, 0.13], p < 0.001) and CA1 (β = 0.05, 95% CI [0.04, 0.07], p < 0.001), with a stronger effect in MEC (β = 0.07, 95% CI [0.05, 0.09], p < 0.001). **(F)** Example flattened LFP power spectra for the same session as in (**D**) from MEC (top) and CA1 (bottom) before (Pre1, lighter shade) and after alcohol (Post1, darker shade), with the aperiodic background subtracted from the full spectrum to isolate periodic components. Gray shading denotes alcohol sessions. **(G)** Theta frequency decreases after alcohol in MEC (β = −0.43, 95% CI [−0.47, −0.38], p < 0.001) and CA1 (β = −0.45, 95% CI [−0.52, −0.38], p < 0.001), with similar effects across regions (β = 0.02, 95% CI [−0.06, 0.11], p = 0.582). **(H)** Theta power decreases in MEC (β = −0.16, 95% CI [−0.17, −0.14], p < 0.001) and CA1 (β = −0.11, 95% CI [−0.13, −0.09], p < 0.001), with a greater reduction in MEC (β = −0.04, 95% CI [−0.07, −0.02], p < 0.001). **(I)** Theta frequency-speed plots for example sessions as in (**F**). Dots (representing the instantaneous theta frequency and speed) and regression lines show Pre1 (light) and Post1 (dark) values. Gray shading indicates alcohol sessions. **(J)** Joint parameter space plot representing the changes in theta frequency-speed slope and intercept (left). The theta frequency-speed slope decreases in MEC (β = −0.004, 95% CI [−0.006, −0.003], p < 0.001) but not in CA1 (β = 0.000, 95% CI [−0.002, 0.003], p = 0.774), yielding a stronger effect in MEC (β = −0.005, 95% CI [−0.008, −0.002], p = 0.002) (top right). The theta frequency-speed intercept decreases after alcohol in MEC (β = −0.47, 95% CI [−0.52, −0.42], p < 0.001) and CA1 (β = −0.56, 95% CI [−0.63, −0.48], p < 0.001), with a marginally greater reduction in CA1 (β = 0.09, 95% CI [0.00, 0.18], p = 0.050) (bottom right). **(K)** The absolute theta frequency-speed correlation decreases in MEC (β = −0.03, 95% CI [−0.04, −0.01], p = 0.003) but is unchanged in CA1 (β = 0.03, 95% CI [0.00, 0.06], p = 0.081), with a greater reduction in MEC (β = −0.05, 95% CI [−0.09, −0.02], p = 0.003). **(L)** Same as (**I**), but representing the theta power-speed relationship. **(M)** Same as (**J**), but for theta power-speed slope and intercept changes (left). The theta power-speed slope increases in MEC (β = 0.0009, 95% CI [0.0004, 0.0013], p < 0.001) and CA1 (β = 0.0015, 95% CI [0.0007, 0.0023], p < 0.001), with no regional difference (β = −0.0006, 95% CI [−0.0015, 0.0003], p = 0.179) (top right). The theta power-speed intercept decreases in MEC (β = −0.15, 95% CI [−0.16, −0.14], p < 0.001) and CA1 (β = −0.11, 95% CI [−0.13, −0.09], p < 0.001), with a larger reduction in MEC (β = −0.04, 95% CI [−0.07, −0.02], p < 0.001) (bottom right). **(N)** The absolute theta power-speed correlation increases in MEC (β = 0.04, 95% CI [0.02, 0.06], p = 0.001) and CA1 (β = 0.08, 95% CI [0.04, 0.12], p < 0.001), with comparable effects across regions (β = −0.04, 95% CI [−0.08, 0.01], p = 0.091). **(O)** Same as (**I**), but representing the aperiodic exponent-speed relationship. **(P)** Same as (**J**), but for the aperiodic exponent-speed slope and the intercept changes (left). The aperiodic exponent-speed slope becomes more negative in both MEC (β = −0.0017, 95% CI [−0.0022, −0.0012], p < 0.001) and CA1 (β = −0.0016, 95% CI [−0.0024, −0.0008], p < 0.001), with no regional difference (β = −0.0001, 95% CI [−0.0010, 0.0009], p = 0.837) (top right). The aperiodic exponent-speed intercept increases in MEC (β = 0.10, 95% CI [0.09, 0.11], p < 0.001) and CA1 (β = 0.05, 95% CI [0.03, 0.07], p < 0.001), with a larger increase in MEC (β = 0.05, 95% CI [0.03, 0.07], p < 0.001) (bottom right). **(Q)** The absolute aperiodic exponent-speed correlation increases in MEC (β = 0.07, 95% CI [0.05, 0.09], p < 0.001) and CA1 (β = 0.09, 95% CI [0.05, 0.13], p < 0.001), with similar effects across regions (β = −0.02, 95% CI [−0.06, 0.03], p = 0.456). Violin plots show Post1–Pre1 differences for saline (light) and alcohol (dark), excluding outliers. Gray background indicates alcohol sessions. Joint parameter space plots show Post1–Pre1 differences for saline (light) and alcohol (dark) raw slope and intercept values simultaneously, excluding outliers. MEC, blue; CA1, violet. Solid dots show EMM; vertical lines on top denote 95% CI. *p < 0.05, **p < 0.01, ***p < 0.001; n.s., not significant. We used robust linear mixed-effects models throughout, of the form: variable ∼ trial*injection*region + speed*region + (1|session) + (1|mouseID); with corresponding sample sizes (saline/alcohol sessions; N mice): MEC: 353/331 (N=27) and CA1: 133/119 (N=13). See also Figure S6.

### Alcohol increases the coupling between speed and instantaneous firing rate in fast-spiking speed cells across the septo-hippocampal-entorhinal formation

We next probed another functional property of FS cells, namely, their modulation of firing rate with speed. The MEC, CA1 region of the HC, and the MS all contain speed-modulated neurons^62,79–84^. While we found an abundance of positively modulated speed cells in all three regions, there were a considerable number of negatively modulated speed cells only in the MS (Figure 5A). Single-cell linear decoding of speed using instantaneous firing rates exhibited enhanced decoding in positive FS speed cells following alcohol administration in the MEC, CA1, and MS (Figure 5B-C). Alcohol increased the speed score of the positive FS speed cells to a similar extent across all three regions (Figure 5D). Speed cells have been shown to exhibit either a linear or a saturating exponential relationship between instantaneous rate and speed^62,84^. Among the positively speed-tuned FS cells, most neurons exhibited a saturating exponential relationship, whereas only a minority demonstrated a linear relationship (Figure 5E-G). Therefore, for subsequent analysis, we considered only positively speed-tuned FS cells that exhibited a saturating exponential relationship. Functionally defining the relationship between speed and instantaneous rate allowed us to go beyond simple correlation and examine signal and noise variance (variability). As expected, given the increase in speed score, for the saturating exponential positive FS speed cells, the goodness of fit and the signal-to-noise ratio increased following alcohol administration (Figure 5H, I). However, this enhancement was due to increased signal variance rather than reduced noise variance (Figure 5J, K). All these analyses were performed using a robust LME model after controlling for differences in speed and rate (see Table S1, tab “Figure5”). Thus, despite differences in rate reduction in FS cells across the three regions, speed representation consistently increases, with a greater proportion of spikes carrying speed information.

**Figure 5.**
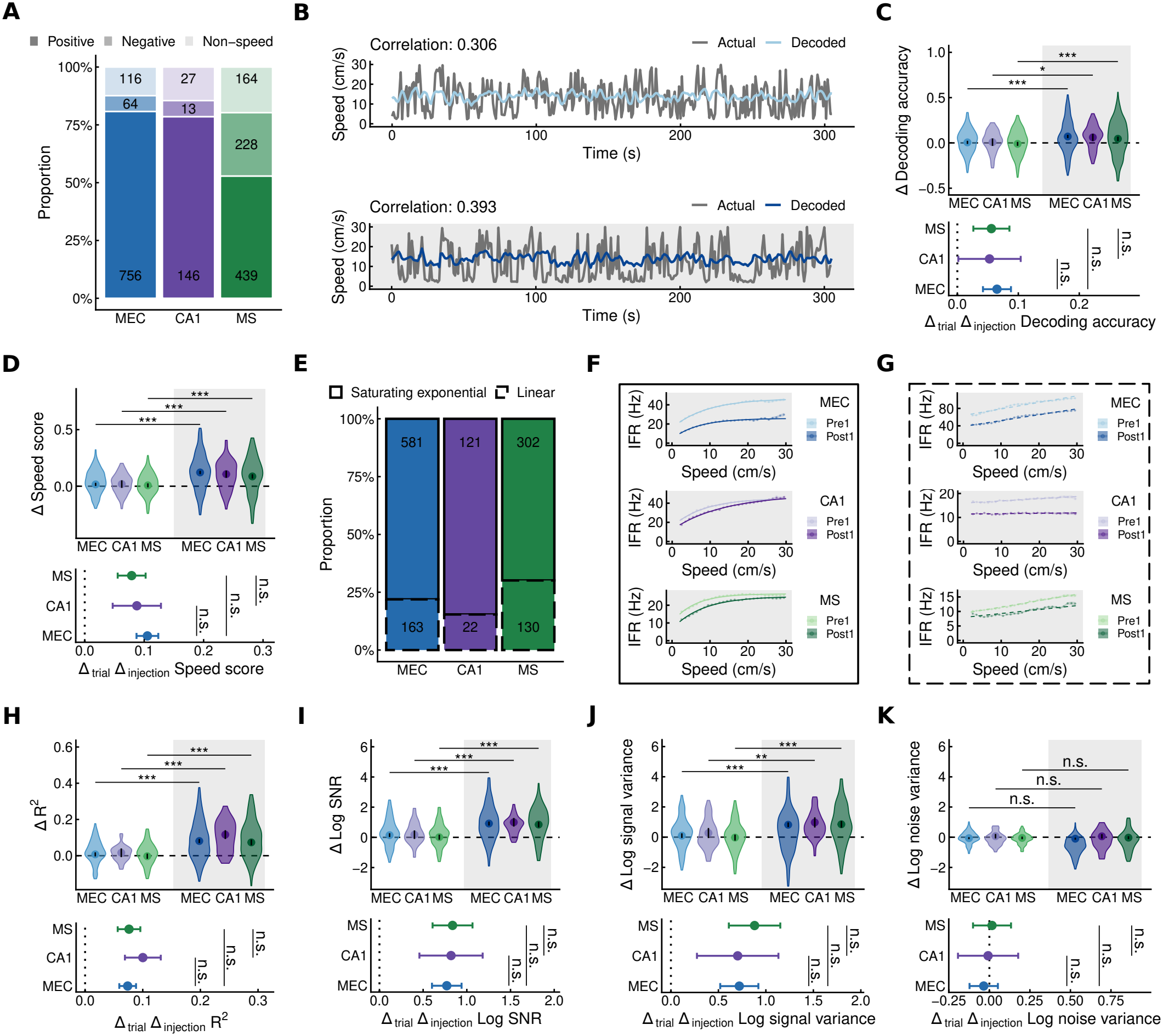
Alcohol enhances speed coding and signal fidelity in speed-modulated fast-spiking neurons across regions. **(A)** Proportions of positively, negatively, and non-speed-modulated fast-spiking cells in MEC, CA1, and MS. Numbers indicate cell counts; transparency denotes modulation type. **(B)** Example decoding of locomotor speed from a single MEC FS neuron during the final 5 min of Pre1 (light blue; top) and Post1 (dark blue; bottom) trials. The linear decoder was trained on the first 70% of the Pre1 trial (14 min). Actual speed is shown in gray. Decoding accuracy is quantified as the Pearson correlation between actual and decoded speed. **(C)** Decoding accuracy from positively speed-modulated fast-spiking cells increases after alcohol in MEC (β = 0.06, 95% CI [0.04, 0.09], p < 0.001), CA1 (β = 0.05, 95% CI [0.00, 0.10], p = 0.043) and MS (β = 0.06, 95% CI [0.03, 0.09], p < 0.001) (top). Effects do not differ across regions (MEC vs CA1: β = 0.01, 95% CI [−0.05, 0.08], p = 0.904; MEC vs MS: β = 0.01, 95% CI [−0.04, 0.05], p = 0.881; CA1 vs MS: β = 0.00, 95% CI [−0.07, 0.07], p = 0.994) (bottom). **(D)** Speed scores of positively speed-modulated fast-spiking cells increase in MEC (β = 0.11, 95% CI [0.09, 0.12], p < 0.001), CA1 (β = 0.09, 95% CI [0.05, 0.13], p < 0.001), and MS (β = 0.08, 95% CI [0.06, 0.10], p < 0.001) (top), with no regional differences (MEC vs CA1: β = 0.02, 95% CI [−0.04, 0.07], p = 0.714; MEC vs MS: β = 0.03, 95% CI [−0.01, 0.06], p = 0.189; CA1 vs MS: β = 0.01, 95% CI [−0.05, 0.06], p = 0.930) (bottom). **(E)** Proportions of positively speed-modulated fast-spiking cells classified as linear or saturating exponential across regions. Numbers indicate cell counts; line styles denote model type. **(F)** Example saturating exponential speed-rate tuning curves from MEC, CA1, and MS (Pre1: light; Post1: dark). Points indicate firing rates; shaded regions show 95% CIs; solid lines denote model fits. **(G)** Linear speed-rate tuning curves, as in (**F**), with dotted regression lines. **(H)** Goodness of fit (R²) for saturating exponential cells increases after alcohol in MEC (β = 0.07, 95% CI [0.06, 0.09], p < 0.001), CA1 (β = 0.10, 95% CI [0.07, 0.13], p < 0.001), and MS (β = 0.08, 95% CI [0.06, 0.10], p < 0.001) (top), with no regional differences (MEC vs CA1: β = −0.03, 95% CI [−0.07, 0.01], p = 0.290; MEC vs MS: β = 0.00, 95% CI [−0.03, 0.03], p = 0.981; CA1 vs MS: β = 0.02, 95% CI [−0.02, 0.07], p = 0.408) (bottom). **(I)** Log signal-to-noise ratio increases in MEC (β = 0.77, 95% CI [0.60, 0.94], p < 0.001), CA1 (β = 0.82, 95% CI [0.46, 1.18], p < 0.001), and MS (β = 0.84, 95% CI [0.61, 1.07], p < 0.001) (top), with comparable effects across regions (MEC vs CA1: β = −0.05, 95% CI [−0.53, 0.43], p = 0.969; MEC vs MS: β = −0.07, 95% CI [−0.41, 0.27], p = 0.892; CA1 vs MS: β = −0.02, 95% CI [−0.53, 0.49], p = 0.997) (bottom). **(J)** Log signal variance increases in MEC (β = 0.72, 95% CI [0.52, 0.92], p < 0.001), CA1 (β = 0.70, 95% CI [0.27, 1.13], p = 0.001), and MS (β = 0.88, 95% CI [0.61, 1.15], p < 0.001) (top), with no regional differences (MEC vs CA1: β = 0.02, 95% CI [−0.55, 0.58], p = 0.997; MEC vs MS: β = −0.16, 95% CI [−0.56, 0.24], p = 0.619; CA1 vs MS: β = −0.18, 95% CI [−0.78, 0.43], p = 0.771) (bottom). **(K)** Log noise variance remains unchanged in MEC (β = −0.03, 95% CI [−0.12, 0.05], p = 0.434), CA1 (β = −0.01, 95% CI [−0.19, 0.18], p = 0.932), and MS (β = 0.02, 95% CI [−0.10, 0.13], p = 0.786) (top), with no regional differences (MEC vs CA1: β = −0.03, 95% CI [−0.27, 0.22], p = 0.965; MEC vs MS: β = −0.05, 95% CI [−0.23, 0.12], p = 0.772; CA1 vs MS: β = −0.02, 95% CI [−0.29, 0.24], p = 0.974) (bottom). Violin plots show Post1–Pre1 differences for saline (light) and alcohol (dark), excluding outliers. MEC: blue; CA1: violet; MS: green. Gray background indicates alcohol sessions. Solid dots show EMM; vertical lines on top denote 95% CI. *p < 0.05, **p < 0.01, ***p < 0.001; n.s., not significant. Robust linear mixed-effects models were used throughout and were of the form: variable ∼ trial*injection*region + MFR*region + speed*region + (1|mouseID) + (1|uniqueID). Sample sizes for decoding speed (**C**) and speed score (**D**) analyses (saline/alcohol neurons; N mice): MEC: 370/386 (N=25), CA1: 72/74 (N=12), MS: 224/215 (N=12). Model-based analyses (**H**)**–**(**K**): MEC: 237/267 (N=24), CA1: 55/49 (N=11), MS: 138/123 (N=12).

### Alcohol enhances synchrony within MEC and HC and makes the theta rhythm hyper-persistent

Given the increase in ordered activity at the single-cell level, we wondered if there is evidence of enhanced ordered firing at the multicellular level. To study this, we employed the spike-time tiling coefficient metric (synchrony index), which measures the degree of co-activity between neuronal pairs (Figure 6A)^85^. Alcohol increases the synchrony index between FS cell pairs in the MEC but not in the CA1, between FS and excitatory cells in both regions, and for excitatory cell pairs in the MEC but not in the CA1 (Figure 6B-D). To probe the potential reasons for the enhanced synchrony in the hippocampo-entorhinal region, we investigated the LFP theta in greater detail. We specifically computed the autocorrelation of the theta epochs during periods of mobility and fit a damped harmonic oscillator model to partition the effects of frequency changes and decay (Figure 6E)^86,87^. We found that alcohol increases the decay time constant of the LFP theta in MEC and CA1 to a similar extent, indicating that the system takes longer to lose information about its past states (Figure 6F). Because this increase in the decay time constant might reflect a lower theta frequency or longer theta cycling, we next investigated the quality factor, which quantifies the number of coherent cycles before the rhythm decorrelates into background noise. We found that the quality factor increased (Figure 6G) in both MEC and CA1, suggesting decreased damping and longer theta cycles. To probe cycle-to-cycle timing rigidity in greater detail, we investigated the temporal decay of theta phases^88,89^. To this end, we computed the instantaneous phases of each theta bout and the temporal phase autocorrelation by measuring phase-locking across successive time lags. We fit an exponential decay function to the temporal phase-locking function to obtain a theta phase decay time constant (Figure 6H). We found that the theta phase decay time constant increased in both regions to a similar extent (Figure 6I), suggesting that variability in theta phases over time decreased. To ensure that this increase in phase rigidity is independent of slower theta frequency, we computed frequency-normalized phase persistence in theta cycles and found a similar increase in both regions (Figure 6J). Both synchrony and LFP analyses were performed using a robust LME model after controlling for differences in speed (see Table S1, tab “Figure6”). Thus, there is greater synchrony following alcohol at the multicellular level, and a hyper-persistent, less variable theta rhythm in MEC and CA1.

**Figure 6.**
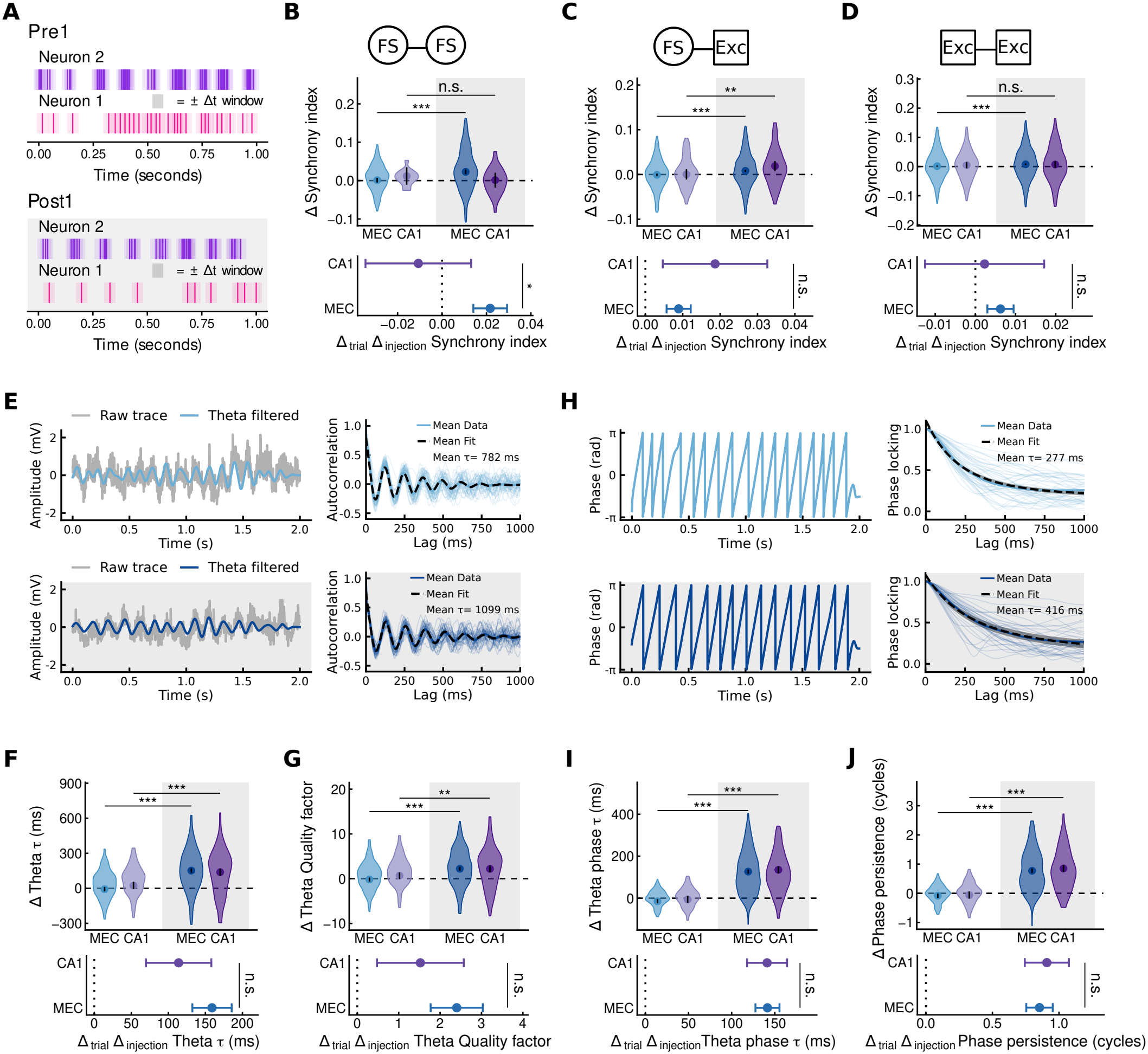
Alcohol enhances synchrony within MEC and CA1 and leads to hyper-persistence of the theta rhythm. **(A)** Representative example of a neuron pair’s activity illustrating the Spike Time Tiling Coefficient (STTC) calculation, a measure of synchrony. STTC (synchrony index) quantifies the probability of spikes in one neuron occurring within a Δt window of another neuron’s spike, adjusted for activity time. It is a symmetric measure (see Methods). This FS-FS pair in MEC shows increased synchrony after alcohol administration despite a reduced firing rate. **(B)** The synchrony index increases in FS-FS cell pairs after alcohol in MEC (β = 0.022, 95% CI [0.014, 0.029], p < 0.001), but not in CA1 (β = −0.011, 95% CI [−0.034, 0.013], p = 0.379), using a lag window of 25 ms. MEC pairs are significantly more synchronized than CA1 pairs (β = 0.032, 95% CI [0.007, 0.057], p = 0.011). Sample sizes (saline/alcohol neuron pairs; N mice): MEC: 361/405 (N = 17) and CA1: 37/43 (N = 10). **(C)** The synchrony index increases in FS-Exc cell pairs after alcohol in MEC (β = 0.009, 95% CI [0.006, 0.012], p < 0.001) and CA1 (β = 0.019, 95% CI [0.005, 0.033], p = 0.009), using a lag window of 25 ms. There is no difference between regions (β = −0.010, 95% CI [−0.024, 0.005], p = 0.184). Sample sizes (saline/alcohol neuron pairs; N mice): MEC: 2596/2383 (N = 24) and CA1: 169/119 (N = 9). Exc: excitatory **(D)** The synchrony index increases in Exc-Exc pairs after alcohol in MEC (β = 0.006, 95% CI [0.003, 0.010], p < 0.001), but not in CA1 (β = 0.002, 95% CI [−0.012, 0.017], p = 0.761), using a lag window of 250 ms. The regions do not differ (β = 0.004, 95% CI [−0.011, 0.019], p = 0.610). Sample sizes (saline/alcohol neuron pairs; N mice): MEC: 4613/3705 (N = 25) and CA1: 270/175 (N = 9). **(E)** Representative 2-second epochs of raw LFP (gray) and theta-band filtered signal (light and dark blue) before (top) and after (bottom) alcohol injection in MEC (left). A damped harmonic oscillator model was fit independently to each mobility-associated theta epoch (lighter traces) to extract the bout-level theta decay time constant (τ), and the resulting parameters were averaged across the trial. The average autocorrelation across all individual theta bouts is shown as a bold line (light blue (top): Pre1, dark blue (bottom): Post1) (right). The mean fit is overlaid as a black dashed line, along with the 95% CI (dark gray) of the parameter estimates. **(F)** Alcohol increases the time constant of theta decay in MEC (β = 158.94, 95% CI [132.42, 185.48], p < 0.001) and CA1 (β = 113.90, 95% CI [69.76, 158.04], p < 0.001), with no difference between regions (β = 45.05, 95% CI [−6.45, 96.54], p = 0.086). **(G)** Alcohol increases the quality factor of theta oscillations in MEC (β = 2.40, 95% CI [1.77, 3.03], p < 0.001) and CA1 (β = 1.52, 95% CI [0.48, 2.57], p = 0.004), implying more theta cycles, with no difference between regions (β = 0.87, 95% CI [−0.34, 2.10], p = 0.159). **(H)** Instantaneous phase extracted via Hilbert transform from the theta-filtered signals in (**E**) (left). The phase-locking value decay for each individual mobility-associated theta epoch is modeled with an exponential decay function to extract the bout-level phase decay time constant (τ) and asymptote. The average phase-locking value decay across the trial is shown as a bold line (light blue: Pre1, dark blue: Post1) (right). The mean fit, representing the average of estimates, is overlaid as a black dashed line along with the 95% CI (dark gray). **(I)** Alcohol increases the time constant of theta phase decay in MEC (β = 141.49, 95% CI [127.56, 155.42], p < 0.001) and CA1 (β = 141.04, 95% CI [117.84, 164.23], p < 0.001), with no difference between regions (β = 0.46, 95% CI [−26.60, 27.52], p = 0.974). **(J)** Alcohol increases the frequency-normalized phase persistence in theta cycles in MEC (β = 0.85, 95% CI [0.75, 0.95], p < 0.001) and CA1 (β = 0.91, 95% CI [0.74, 1.07], p < 0.001), with no difference between regions (β = −0.06, 95% CI [−0.25, 0.14], p = 0.576). Violin plots show Post1–Pre1 differences for saline (light) and alcohol (dark), excluding outliers. MEC: blue; CA1: violet. Gray background indicates alcohol sessions. Solid dots show EMM; vertical lines on top denote 95% CI. *p < 0.05, **p < 0.01, ***p < 0.001; n.s., not significant. We used robust linear mixed-effects models throughout. (**B**), (**C**), and (**D**) Synchrony index models were of the form: STTC ∼ trial*injection*region + speed*region + (1|mouseID) + (1|uniqueID1) + (1|uniqueID2). (**F**), (**G**), (**I**), and (**J**) LFP models were of the form: variable ∼ trial*injection*region + speed*region + (1|mouseID). Corresponding sample sizes (saline/alcohol sessions; N mice): MEC: 356/335 (N = 27) and CA1: 133/119 (N = 13).

### Alcohol does not affect the firing rate of mPFC cells, enhances speed coding at the cellular level, and reduces theta rhythm at the network level

Finally, we investigated the activity of the medial prefrontal cortex (mPFC), a region involved in cognitive flexibility^90–92^ and top-down control of memory processes^34,93,94^. We performed in vivo electrophysiology from the mPFC (Figure 7A, top). About 18% of the cells were classified as fast-spiking based on waveform features and firing rate (Figure 7A, bottom). Neither FS cells nor non-FS cells exhibited changes in firing rate (Figure 7B, C; see also Figure S7A, B) following alcohol administration. Among FS cells, most were positively speed-modulated or non-speed-modulated, with only a low proportion negatively modulated (Figure 7D, top). Consistent with other regions, the speed score increased in positively speed-modulated cells (Figure 7D, bottom). These cells showed either a linear or a saturating exponential relationship between speed and instantaneous firing rate, with the latter being more common (Figure 7E). For positively speed-modulated FS cells with saturating exponential relation, the goodness of fit (Figure 7F) and the signal-to-noise ratio (Figure S7C) increased following alcohol administration, due to increased signal variance (Figure S7D) and no change in noise variance (Figure S7E), similar to what was observed in MEC, CA1, and MS. At the network level, we observed a reduction in both theta frequency and power (Figure 7G-I) and an increase in the aperiodic exponent (Figure S7F), indicating a higher inhibitory tone. We further examined theta rhythm decay and found that the theta decay time constant increased (Figure 7J). However, unlike MEC and CA1, the quality factor did not increase in the mPFC, suggesting that the increase in the theta decay time constant was due to a slower theta frequency rather than an increase in the number of theta cycles (Figure 7K). However, the theta phase decay time constant did increase following alcohol administration, as seen in MEC and CA1. This increase was independent of theta frequency slowing, since the frequency-normalized phase persistence in theta cycles also increased (Figure S7G), indicating increased phase rigidity. All analyses were performed using robust LME models after controlling for speed differences (see Table S1, tab “Figure7”). Firing rate was included as an additional covariate for speed score and goodness of fit. Thus, mPFC is less vulnerable to rate-related effects of alcohol than MEC and CA1. Additionally, although theta frequency and power decrease, rhythm hyper-persistence appears only in the phase domain—not as an increase in the number of theta cycles.

**Figure 7.**
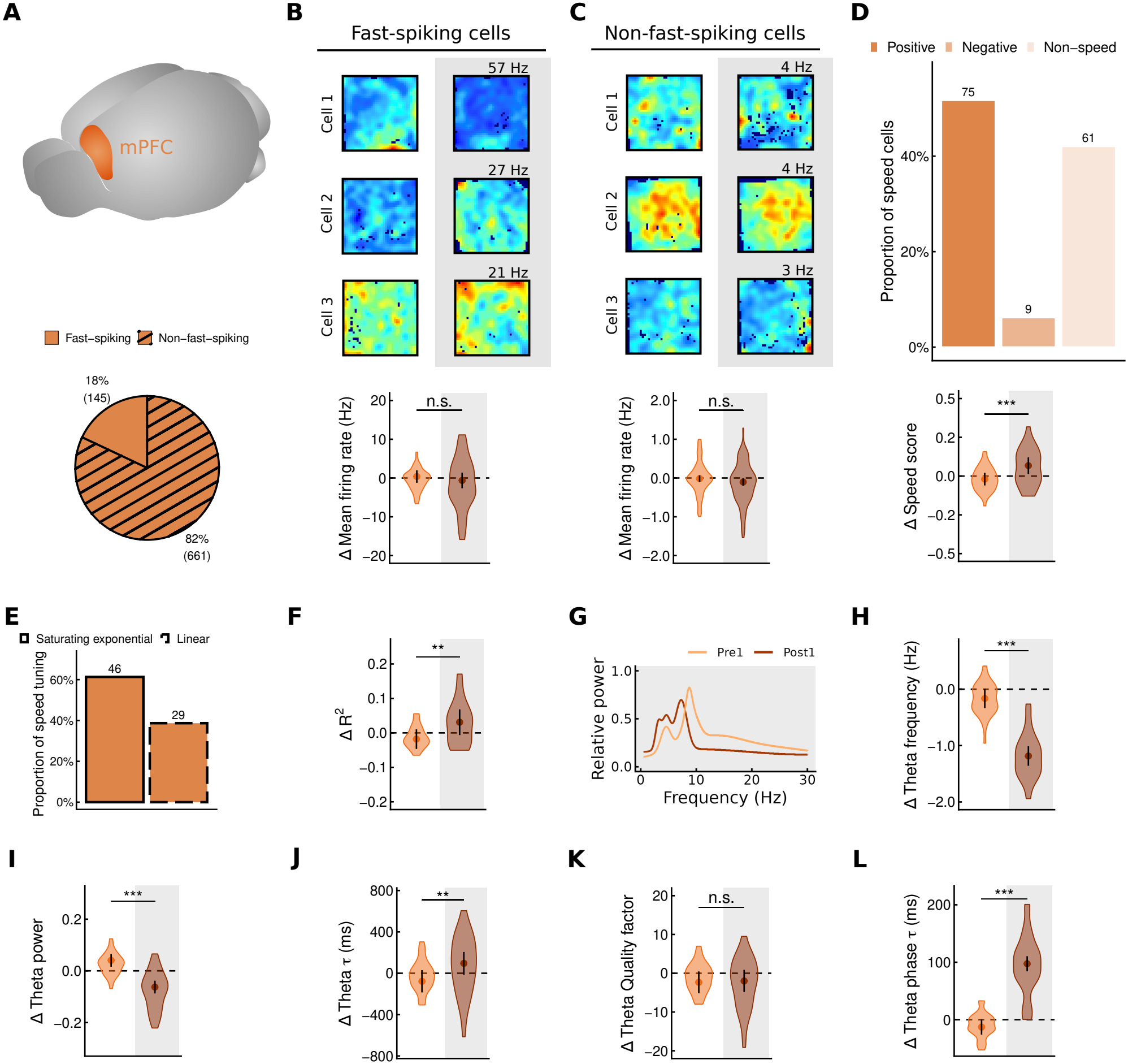
Alcohol does not affect the firing rate of mPFC cells, enhances speed coding at the cellular level, and reduces the theta rhythm at the network level. **(A)** Schematic of the mouse brain highlighting the medial prefrontal cortex (mPFC; orange), where in vivo tetrode recordings were performed (top). Pie chart showing the proportions of fast-spiking and non-fast-spiking cells; numbers indicate cell counts and proportions (bottom). **(B), (C)** Example rate maps of fast-spiking (**B**) and non-fast-spiking (**C**) cells during alcohol sessions (top). Pre1 (left) and Post1 (right) maps are scaled to the peak firing rate across trials (indicated above each Post1 map); gray background indicates the post-alcohol administration period. Rate maps: navy, inactive; red, peak firing. Mean firing rate (MFR ∼ trial*injection + speed + (1|mouseID) + (1|uniqueID)) remains unchanged after alcohol relative to saline in both fast-spiking cells (**B**: β = −1.01, 95% CI [−2.70, 0.67], p = 0.238) and non-fast-spiking cells (**C**: β = −0.09, 95% CI [−0.18, 0.00], p = 0.052) (bottom). Sample sizes (saline/alcohol neurons; N mice): fast-spiking, 84/61 (N = 4); non-fast-spiking, 380/281 (N = 4). **(D)** Proportions of positively, negatively, and non–speed-modulated fast-spiking cells in mPFC. Numbers indicate cell counts; transparency denotes modulation type (top). Speed score (Speed_score ∼ trial*injection + MFR + speed + (1|mouseID) + (1|uniqueID)) of positively speed-modulated fast-spiking cells increases in mPFC after alcohol administration (β = 0.09, 95% CI [0.04, 0.13], p < 0.001) (bottom). Sample size (saline/alcohol neurons; N mice): 45/30 (N = 4). **(E)** Proportions of positively speed-modulated fast-spiking cells with a linear or saturating exponential relationship between speed and instantaneous rate. Numbers indicate cell counts; line styles denote model type. **(F)** Goodness of fit (R² ∼ trial*injection + MFR + speed + (1|mouseID) + (1|uniqueID)) increases after alcohol in saturating exponential cells (β = 0.05, 95% CI [0.02, 0.08], p = 0.003). Sample size (saline/alcohol neurons; N mice): 22/15 (N = 4). **(G)** Flattened LFP power spectrum from an example session, with the aperiodic background subtracted from the full spectrum to isolate periodic components. Pre1 (light) and Post1 (dark) spectra are overlaid for an alcohol session. **(H)** Theta frequency decreases after alcohol relative to saline (β = −1.02, 95% CI [−1.19, −0.85], p < 0.001). **(I)** Theta power decreases after alcohol relative to saline (β = −0.10, 95% CI [−0.13, −0.08], p < 0.001). **(J)** Alcohol increases the time constant of LFP theta oscillation decay (β = 173.28, 95% CI [66.59, 279.97], p = 0.002). **(K)** Alcohol does not affect the quality factor of LFP theta oscillation (β = 0.35, 95% CI [−2.43, 3.13], p = 0.805). **(L)** Alcohol increases the time constant of theta phase decay (β = 110.24, 95% CI [97.35, 123.14], p < 0.001). Violin plots show Post1–Pre1 distributions for saline and alcohol (light and dark orange, respectively), excluding outliers. Gray background indicates alcohol sessions. Solid dots show EMM; vertical lines on top denote 95% CI. *p < 0.05, **p < 0.01, ***p < 0.001; n.s., not significant. We used robust linear mixed-effects models throughout. LFP models (**H**)–(**L**) were of the form: variable ∼ trial*injection + speed + (1|session) + (1|mouseID), with corresponding sample sizes (saline/alcohol sessions; N mice): 42/40 (N = 4). See also Figure S7.

## Discussion

### Summary of the main findings

In this study, in order to investigate the amnesia-inducing properties of alcohol, we investigated how alcohol affects cellular and network-level properties of the MEC, dorsal HC, MS, and mPFC. After validating that alcohol impairs spatial memory in mice at 1.7 g/kg, a dose comparable to human binge-drinking levels, we performed *in vivo* electrophysiological recordings in these regions during random foraging. Consistent with the general notion of alcohol being a depressant at higher doses^95^, alcohol reduced neuronal firing rates across the septo-hippocampal-entorhinal regions, with the MEC being most affected. In contrast, the mean firing rate was not affected in mPFC. All spatially tuned neurons, including grid, border, head direction, and aperiodic spatial cells in the MEC, as well as place cells in CA1, exhibited reduced firing rates. Paradoxically, the tuning properties and representational stability of these cells remained intact. Indeed, as the rate reduction was primarily due to a preferential reduction in out-of-field firing, apparent tuning precision actually improved. Alcohol significantly suppressed the firing rate of FS cells in MEC, but not in CA1, MS, or mPFC. In contrast, theta-rhythmic firing in rhythmic FS cells slowed to a similar extent across MEC, CA1, and MS. Additionally, precision of theta rhythmicity, theta phase-locking, and speed coding increased in speed-modulated cells. Interestingly, these effects were observed across regions, suggesting a common mechanistic basis. At the multi-cell level, we found evidence of enhanced synchrony in the theta-dominated regions of the MEC and CA1. Concordantly, at the network level, LFP activity became more ordered, with a significant reduction in theta frequency and power across MEC and CA1 and an increase in aperiodic activity, indicating a shift in the excitation-inhibition balance towards greater inhibition. The theta rhythm, despite its lower amplitude, completed more cycles and exhibited less phase variability over time. Some of these findings were mirrored in the mPFC, with a slower, lower-amplitude theta rhythm but no increase in the number of theta cycles, while the theta phase did become more rigid. Thus, alcohol shifts the network toward a more ordered, hyper-persistent state, which may reduce neural flexibility and dynamic responses and thereby hinder memory processes.

### Relevance of out-of-field spikes in spatially selective cells

The common effect across all spatial cell types was rate reduction, with greater suppression of out-of-field spikes relative to in-field spikes resulting in the apparent functional properties of spatially tuned neurons remaining intact. This raises the question as to the potential function, if any, of out of field spikes and how they may contribute to memory or navigation. In MEC grid cells, these out-of-field spikes may be shifted in-field spikes, reflecting firing fields that drift across successive entries through the same field rather than random noise^96^. This shifting spatial representation may result from attractor drift, path integration error, predictive or retrospective firing^97^, and conjunctive^17^ or contextual tuning, allowing maps to remap and anchor to relevant features such as rewards^98,99^. In fact, there is growing recognition that out-of-field spikes in MEC spatial cells are not noise: isolated spikes are tightly phase-locked to theta, whereas bursty spikes are more spatially informative. Isolated spikes may therefore provide an orthogonal coding scheme within the same cell^100^. Similarly, out-of-field spikes in place cells in the HC are strongly coupled to theta oscillations and can be predicted from prefrontal cortical activity, suggesting they are also part of active information processing.^101^ The loss of these out-of-field spikes across the MEC and CA1 spatial cell types is associated with reduced flexibility in updating internal representation and cross-regional communication. The mean vector length of spatially tuned cells increased, indicating that the remaining spikes were more precisely aligned with their preferred theta phase, thus demonstrating enhanced rigidity. Together, these findings provide evidence that alcohol renders the internal cognitive map more rigid, less flexible, and less able to engage in cross-regional communication, and this could be a source of alcohol induced memory impairments.

Among all spatially tuned neurons in the MEC, grid cells have received considerable attention in the context of impaired memory. For instance, in mice models of Alzheimer’s disease, the periodicity and/or stability of grid cells are selectively affected^102,103^. Grid cell periodicity is also disrupted during periods of loss of the theta rhythm in the MEC induced by septal inactivation^65,104,105^ which also impairs spatial memory^31^. However, reduced theta frequency and power following alcohol administration failed to disrupt grid cell firing. Indeed, grid cell tuning properties, such as periodicity, spacing, and stability remained intact. Chemogenetic inactivation of PV interneurons in the MEC has been shown to disrupt grid cell firing as a result of increased out-of-field spikes^54^. However, the reduction of FS firing rate in our study (of around 30%) was accompanied by a reduction, not increase, in out of field firing. Administration of anxiolytics alters theta dynamics in a manner similar to our findings with alcohol^78^ but it does not alter rate. Thus, alcohol administration creates a unique range of effects in the MEC, reduced FS firing, slower but more precise theta dynamics, and intact spatial representation with reduced out of field spikes, which as a combination have not previously been reported together as a result of perturbing distinct parts of the septo-hippocampal-entorhinal network, disease modeling, or administration of drugs.

### Rate reduction in FS cells is localized to MEC, while theta rhythmic effects occur across regions

The activity of FS cell firing declined markedly in the MEC, unlike in CA1, MS, and mPFC where there was no change. In contrast to FS rate effects, the effects of alcohol on theta rhythmicity and theta phase-locking were consistent across the septo-hippocampal-entorhinal regions. Rather than a uniform rate suppression, theta-rhythmic FS cells in the MEC became more ordered with less variability in their firing. Conversely, FS cells in MS and CA1 did not significantly decrease their rate after alcohol, but their theta-rhythmic firing reorganized, becoming less variable and more stereotyped. This was also observed alongside enhanced phase-locking to the theta rhythm across regions. Theta rhythmicity in the MEC and CA1 is thought to be orchestrated by PV^+^ long-range projections from the MS that preferentially target PV^+^ FS cells^28,29,106^. These PV^+^ FS cells in the MS seem likely to be critical for the reduced frequency. But given the presence of hippocampal-septal and entorhinal-septal (via hippocampus) feedback loops, the reduced theta frequency might also reflect a network-level setpoint^107–110^. The representation of speed in FS speed cells also increased across all regions. This was again despite differences in the rate changes following alcohol. In the MEC, there are two kinds of signals modulated by speed: firing rate and cellular theta rhythm. While the firing-rate speed signal increases upon MS inactivation, the cellular theta-frequency speed signal decreases^62^. Notably, we found a similar phenotype following alcohol: the firing-rate speed signal increased, and at the LFP level in the MEC, the theta-frequency speed slope became less steep. The markedly more pronounced effects of alcohol on FS cells in the MEC compared to the HC, MS, and mPFC is curious and of unknown origin. Delta-subunit-containing GABA_A_ receptors are known to be particularly sensitive to ethanol and, while not studied in the MEC, are known in other regions to be expressed at higher densities on PV^+^ neurons compared to other inhibitory cell types^111^. Because the MEC has a higher density of PV^+^ neurons than hippocampal^112^ or prefrontal regions, this may partially explain the MEC’s marked sensitivity to alcohol. These δ receptors mediate tonic inhibition^113–115^. Rather than becoming disinhibited, spatial cells also fired less after alcohol, consistent with tonic inhibition of excitatory cells. Because MEC excitatory cells lack strong direct recurrent excitation and rely on E–I–E loops^116,117^, they cannot readily amplify activity when FS firing falls. Together, delta-subunit-containing GABA_A_ receptor abundance on PV+ neurons and MEC’s distinctive connectivity may explain its particular susceptibility to alcohol.

### The LFP becomes more ordered, with a lower EI ratio and a reduced but more persistent theta rhythm in MEC and CA1

Alcohol reduced the complexity of coarse-grained, fast-timescale activity in the temporal domain in both MEC and CA1, as measured by weighted permutation entropy. Similarly, power across frequency bands became more concentrated in both regions, as shown by reduced spectral Shannon entropy. Upon partitioning the spectrum into periodic and aperiodic components, we found after alcohol administration the aperiodic slope increased and became steeper in MEC compared to CA1. This aperiodic slope is considered a proxy for excitation-inhibition balance, and steeper slopes imply decreased excitation-inhibition balance^72–74,118^. For instance, administering benzodiazepines, an anxiolytic, causes a steeper aperiodic slope in the MEG in humans^118^. Thus, the excitation-inhibition balance mirrors the cellular-level results with MEC being more affected than CA1. Within the periodic component, we found that both theta frequency and power reduce, consistent with earlier reports at a lower alcohol dosage^12,38^. This is also consistent with the cellular-level reduction in theta-rhythmic firing. Notably, there was a double dissociation in how the theta frequency and power components, including both theta power and aperiodic slope, relate to speed. While the theta frequency-speed correlation decreased (in MEC) or remained unchanged (in CA1), the theta power and aperiodic slope vs speed correlation increased. Our findings are consistent with previous reports that indicate anxiolytics reduce the theta frequency-speed intercept^77,78,119^. In MEC, however, the theta frequency-speed slope also decreased, which is not observed with anxiolytics^77,78,119^. We found a lower theta power-speed intercept, a steeper theta power-speed slope, and a higher aperiodic exponent-speed intercept and steeper negative slope. These effects occurred in both MEC and HC, suggesting that circuit-level processes that give rise to LFP become more in sync with speed following alcohol administration.

Alcohol also enhanced synchrony, as quantified by the spike time tiling coefficient metric^85^, in both MEC and CA1, with a greater effect in MEC. As we found that the rate was more severely affected in MEC than in CA1, this enhanced synchrony is plausibly due to sparser activity, such that any incoming signal (such as the theta rhythm from the MS) propagates through without being corrupted by local computation or background noise. Consistent with this hypothesis, we found that despite lower theta power, the number of theta cycles increased post alcohol injection, implying that the theta rhythm persisted longer. Further, we found that variability in theta phases decreased, as evidenced by enhanced phase-locking across time lags. Thus, this increased order in LFP theta is also consistent with the cellular-level results of enhanced theta phase-locking.

## Conclusions

Our findings offer two main explanations for how alcohol impairs spatial memory. The first is severe rate suppression in the MEC in contrast to CA1 and MS. Rate disruption in the MEC might disrupt function sufficiently to resemble inactivation or lesion of this region, which is known to disrupt spatial and episodic memory^20,21,120^. Furthermore, reduced gain might be sufficient to impair the ability of the MEC to transmit information to downstream regions. However, the preserved tuning and representational stability of the spatially selective cells in MEC highlight that despite rate reduction, these functional computations are still robust, and for certain cell types are even enhanced. It is plausible that out-of-field spikes in spatially selective cells in the MEC and CA1, and failure of MEC FS cell spiking after alcohol injection, serve important functions that impair spatial memory. However, without understanding their exact roles, this remains speculative. Finally, other downstream regions not considered in this study might receive incomplete or incoherent signals from the MEC and contribute to memory deficits.

The second major effect of alcohol pertains to its impact on theta rhythmicity detected across the septo-hippocampal-entorhinal axis and the mPFC. Specifically, the reduced frequency and ordered theta-rhythmic firing might impair the ability to process information effectively. For instance, upon cooling the medial septum, both the theta frequency and power decreased in the hippocampus^60^. The reduced theta frequency, specifically, was associated with an increased number of errors in a spatial working memory task. Interestingly, consistent with our findings, the spatial tuning properties of place cells in the HC remained intact, and the theta phase relation of individual neurons was conserved. Thus, effects on theta rhythm may be of prime importance in explaining spatial memory deficits. However, as pacing the theta rhythm at or below endogenous theta frequency did not impair performance in the figure-8 maze task (whereas pacing at 10 and 12 Hz did)^32^, the reduction in theta frequency alone may be insufficient to explain the memory impairment.

In sum, we provide evidence of reduced variability from the cellular to the network level across regions, despite varying degrees of rate reduction. This includes preferential suppression of out-field over in-field spikes in spatially selective cells, increased phase-locking to the theta rhythm across all cell types, reduced variability in theta-rhythmic firing across regions, reduced LFP complexity, and reduced variability in the decay of LFP theta phases over time. Such variability, or noise, in a system is not always detrimental and has been postulated to even be necessary for proper functioning. In fact, multiple studies across a range of systems, both biological^121–123^ and artificial^124,125^ (e.g., RNNs), show optimal performance and adaptability in the presence of moderate amounts of noise^126–128^. Thus, hyper-persistent theta might drive memory-impairing effects by reducing the number of available computational states that support flexible, dynamic behavior.

## Methods

### Experimental model and subject details

Recordings from the MEC, CA1 region of the dorsal hippocampus, MS, and mPFC were performed in naive male PV^Cre^, CB^Cre^, and wild-type mice on a C57BL/6N background (included mice: n = 44 mice; MEC: 27, CA1: 13, MS: 13, mPFC: 4). Behavioral experiments were conducted on male WT C57BL/6N mice. Mice were 14–18 weeks old when experiments began and were housed individually on a 12-h dark/light cycle, with water available ad libitum. Training and recordings took place during the light phase. At the start of the electrophysiological and behavioral experiments, mice were food-restricted and maintained at >85% of their free-fed body weight. All procedures were approved by institutional animal care committees and by the governmental supervisory panel on animal experiments of Baden-Württemberg in Karlsruhe and conducted in compliance with the European Council Directive 86/609/EEC. Most recordings involved microdrive implantation in only one region. However, all MS recordings used dual-drive MEC-MS recordings, allowing us to investigate theta phase-locking behavior in the MS relative to the MEC theta rhythm.

### Behavioral tests

#### Eight-arm radial maze task

The training and testing protocol was based on previously described methods (Schmitt et al., 2003^129^; Schlesiger et al., 2021^41^). Mice (n = 10) were trained on an 8-arm radial maze (arms 28 cm long and 5 cm wide) extending from a central platform (18.5 cm in diameter) elevated 40cm from the floor located in a dimly lit room with prominent distal cues. Mice were food restricted to >85% of free food weight prior to the start of training. For each mouse, 4 arms were assigned as baited arms; the baited arms varied between mice but always had the same pattern (e.g., 1,2,5,7). Mice had 4 trials per day with 60 min between trials. At the start of the trial, 1-2 reward pellets (AIN-76A Rodent Tablet 5 mg, TestDiet) were placed in a bowl at the end of each baited arm, and the mouse was placed on the central platform. The trial ended after all pellets had been consumed or 5 min had elapsed, after which the maze was cleaned. Mice were considered to have learned the task when all rewards were collected and total memory errors were < 1 per trial. Once these criteria were reached, testing began. Ten minutes prior to the first trial of the day, mice were administered either saline (10 ml/kg) or alcohol (0.5, 1.0, 1.5, or 2.0 g/kg ethanol in saline at a volume of 10ml/kg) by intraperitoneal (IP) injection. The order of alcohol doses was counterbalanced across animals, and each alcohol day was separated by a saline day. In order to match the time period included in the electrophysiological recordings, only the first post-injection trial was included in the analysis presented here.

#### Continuous spatial alternation on a figure-eight maze

Mice (n = 11) were trained on a figure-8 maze (78 cm long return and stem arms, 36 cm long choice arms, all arms 6 cm wide) located 60 cm above the floor in a dimly lit room with prominent distal cues. In a manner based on Quirk et al.^32^, mice were trained on the task in a series of stages. After 2 days of habituation during which pellets (AIN-76A Rodent Tablet 5 mg, TestDiet) were available along the return arms, mice were trained in a forced alternation configuration for up to 45 minutes per day until they completed this with fewer than 4 reversals (U-turns) over 40 trials. The mice were then trained to run continuously without barriers for 40 trials until they reached a criterion of >75% correct for 3 consecutive days. At this point, a delay zone was introduced on the stem of the maze (extending from the entry of the stem to the halfway point), and mice were trained with a delay of 2 s in the delay zone. After they reached a criterion of >75% correct over 40 trials, the delay was increased to 10 s. Once performance was stable for three consecutive days, they were injected with either saline (10ml/kg) or alcohol (1.7g/kg ethanol in saline at a volume of 10ml/kg) IP 10 minutes prior to the start of testing. They were then tested for 30 min or 40 trials (whichever was reached first).

#### Probabilistic reversal-learning

Training and testing were conducted in Med Associates mouse operant chambers (ENV-307W-CT, Med Associates, Fairfax, VT, USA) located inside individual sound- and light-attenuating cubicles (ENV-018V). Each chamber was equipped with a light on one wall (the “house light”) and on the opposite wall two retractable levers with a “lever light” above them on either side of a pellet dispenser receptacle. The training and testing protocol was based on Verharen et al^45^. Mice (n = 11) were restricted to >85% of their free food weight. Sessions began with illumination of the house light and insertion of both levers; one of the two levers was randomly selected as the “high-probability” lever and the other as the “low-probability” lever. On 80% of trials, pressing the high-probability lever led to the simultaneous extinguishing of the house light, illumination of both lever lights, retraction of both levers, and pellet delivery (AIN-76A Rodent Tablet 10 mg, TestDiet). Seven seconds later, the next trial began. On 20% of trials, pressing the high-probability lever led to the extinguishing of the house light and retraction of both levers. Twenty seconds later, the next trial began. Pressing the low-value lever led to the same pellet delivery sequence on 20% of trials and the non-rewarded sequence on 80% of trials. Determination of the response outcome was through independent sampling - the outcome of the previous trial did not alter the probability of reward in the next trial. After pressing the high-probability lever for eight consecutive trials, the contingencies were reversed such that the high-probability lever became the low-probability lever and vice versa. This reversal pattern was repeated throughout the session. Session length was 60 min until performance was stable, at which point testing sessions were reduced to 30 min. Mice were injected with saline (10 ml/kg) or alcohol (1.7g/kg ethanol in saline at a volume of 10 ml/kg) IP 10 min prior to the start of the session.

### *In vivo* electrophysiological recordings

#### Microdrive implantation

Before implantation, we constructed tetrodes by twisting tungsten wire (California Fine Wire Company), which were then mounted in custom-designed microdrives (Axona) that allowed individual movement of the tetrodes, with each drive containing 4 to 8 tetrodes. During surgery, we mounted mice in a stereotaxic apparatus and kept them under isoflurane anesthesia (1.0%–2.5%). A craniotomy was made above the MEC, CA1, or mPFC, dura mater was removed, and tetrodes were implanted: MEC: ∼0.3 mm in front of the transverse sinus, 3.1 mm lateral to the midline, at an angle of 7° in the posterior plane; CA1: AP: −1.8 mm from bregma, ML: −1.7 mm, DV: −0.7 mm; mPFC: AP: +2.1 mm, ML: −0.1 mm, DV: −1.2 mm. For animals with MS-MEC dual drives, an additional microdrive with tetrodes was implanted into MS at AP: +1.0 mm, ML: +0.4 mm, DV: −2.7 mm, at a 5° angle toward the superior sagittal sinus. For the PV^Cre^ and CB^Cre^ animals, prior to the microdrive implantation, a total of 600 nL of pAAV-EF1a-double floxed-hChR2(H134R)-mCherry-WPRE-HGHpA was injected into the MS using a glass pipette at AP: +1.00 mm, ML: ± 0.0 mm, DV: −4.20 & −3.80 mm, with at least 3 minutes of waiting time after each injection. The virus was a gift from Karl Deisseroth and obtained from Addgene. This was followed by placing an optic fiber (CFML22U-20, Thorlabs) in the MS at AP: +1.00 mm, ML: ± 0.0 mm, DV: −4.00 mm, or implanting a microdrive containing tetrodes and an optic fiber (CFML22U-20, Thorlabs) at the coordinates described above. The results presented here contain no optogenetic manipulations. Carprofen was administered on the day of surgery and 2 days post-surgery. Mice were allowed > 7 days to recover, after which food restriction and training began.

#### Data acquisition equipment

An RHD2000 data acquisition system (Intan Technologies) was used to acquire and digitize electrophysiological signals at a sampling rate of 20 kHz. Head-mounted microdrives implanted in the mice were linked to the acquisition system via an ultrathin SPI cable (Intan Technologies), with signal amplification provided by an RHD headstage (Intan Technologies). To triangulate the animal’s location within the open-field arena, three LEDs (red, green, and blue) were mounted to the headstage. The positions of these LEDs were captured at 50 Hz using a camera (DFK 23GM021, The Imaging Source) running positrack software (https://github.com/kevin-allen/positrack). This tracking signal was routed into the data acquisition system, allowing timestamps for every position sample to be logged concurrently with the electrophysiological data via ktan software (https://github.com/kevin-allen/ktan).

#### Experimental design

Following the recovery period, all mice underwent food restriction and were trained to forage for sugar pellets (Ain-76A Rodent Tablet 5 mg, TestDiet) randomly scattered by a dispenser (Med Associates) within a black open-field arena (70 cm × 70 cm × 30 cm) featuring a polarizing white cue card (21 cm × 30 cm) mounted on one wall. The training paradigm was similar to one reported in an earlier study^130^. Initial training consisted of two to three 20-minute open-field sessions per day for at least 3 days, with the implanted microdrive disconnected from the data acquisition system until the animals learned to consume most of the dispensed pellets. Between and following trials, the mice were placed in a rest box (35 cm × 35 cm) for at least 5 minutes. Next, the animals were habituated to foraging with their implanted microdrives linked to the data acquisition system via the cable and amplifier, completing two or three 20-minute open-field trials daily for at least 3 days. Throughout this training phase, tetrodes were incrementally lowered until distinct action potentials appeared in the local field potential (LFP). The corresponding recording protocol began once the mice demonstrated good coverage across all open-field trials for at least two consecutive training days.

The recording session included at least two open-field foraging trials (Figure 1F). The first trial, which lasted 20 minutes, served as the baseline and was followed by a 10-minute rest in the rest box. Immediately before the next open-field trial, mice were administered either saline (10ml/kg) or alcohol (1.7 g/kg ethanol in saline at a volume of 10ml/kg) by IP injection. This trial lasted 30 minutes. To match the duration of the first trial and allow the brain alcohol concentration to plateau^131^, we excluded the first 10 minutes and analyzed only the final 20 minutes of the second trial. Across sessions mice were injected with saline or alcohol in an alternating order and alcohol sessions were always followed by a rest day to ensure the effects of alcohol had worn off. After each paired recording day, consisting of a saline session and an alcohol session with adequate coverage and intact electrophysiological and tracking data, we lowered the tetrodes by about 30-60 μm (∼30 μm for tetrodes in MEC and CA1, and ∼60 μm for those in MS and mPFC) to reach new neurons for the next recording session. We repeated this procedure until no more neurons could be recorded and/or the electrophysiological signal indicated that the tetrodes had passed the region of interest.

#### Histology

Following the electrophysiological recordings, mice were deeply anesthetized using ketamine and xylazine, then transcardially perfused with phosphate-buffered saline (PBS) followed by 4% formaldehyde (Histofix, Roti) for fixation. Heads were stored in 4% formaldehyde at 4°C overnight prior to brain extraction. Subsequently, the tissue was cut into 50 µm coronal or sagittal sections on a vibratome, mounted onto Superfrost Plus slides (Thermo Scientific), and stained with Cresyl violet to identify tetrode track locations. In mice that received both a virus injection and tetrodes in the MS, alternating serial sections were stained with Cresyl violet and DAPI. All sections were then imaged using a slide scanner (Zeiss AxioScan Z1). For most included mice, tetrode placements were confirmed to fall within the boundaries of the corresponding regions as defined by the Paxinos and Franklin mouse brain atlas (Academic Press, 2001)^132^ (Figure S1).

#### Data analysis

Custom R, Python, and MATLAB scripts were used for all analyses. The ‘relectro’ R package was used to compute basic electrophysiological properties such as spike waveform properties, mean firing rates, and spatial properties (https://github.com/kevin-allen/relectro).

#### Spike sorting and unit quality

Offline band-pass filtering (0.8–5 kHz) was applied to the recorded electrophysiological signal, from which spikes of individual neurons were then extracted. Using automatic clustering software (https://github.com/klusta-team/klustakwik), spikes were grouped into distinct clusters (i.e., putative neurons) and subsequently refined manually with the “Klusters” graphical interface (http://neurosuite.sourceforge.net/). Analysis was restricted to active neurons, defined as those maintaining a mean firing rate greater than 0.1 Hz in every open-field trial. To evaluate cluster quality, spike-time autocorrelations were computed over a 0–25 ms window using 0.5 ms bins. Specifically, a refractory period ratio was determined for each putative neuron by dividing the average spike count within the 0–1.5 ms window by the peak spike count in any bin within the 5–25 ms window. Only neurons with a refractory ratio below 0.15 were classified as single units and included in further analysis.

#### Spike waveform parameters

For each neuron, the mean spike waveform was calculated from the bandpass-filtered signal recorded by the tetrode wire with the largest spike amplitude. The trough-to-peak latency and spike asymmetry of the mean waveform were measured within a 3-ms window centered on the minimum voltage (the spike trough). Spike asymmetry was calculated as:

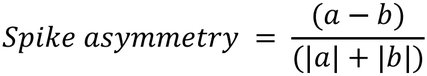

where a and b are the baseline-to-peak amplitudes of the mean spike waveform.

#### Processing of the tracking coordinates

Before calculating firing rate maps, all tracking data from open-field trials were rescaled and aligned so that the bottom-left corner of each box had x-y coordinates (0,0) and the top-right corner had coordinates (70,70).

#### Firing rate maps

For each trial, the open-field environment was divided into 2 × 2 cm bins. For each neuron, the mean firing rate in each bin was calculated by dividing the number of spikes by the time spent there. Each resulting map was smoothed with a Gaussian kernel (standard deviation: 3 cm). Only periods when mice were running at speeds ≥ 2 cm/s were included in the firing-rate maps.

#### Firing field detection and characterization

Spatial firing fields were identified iteratively from each cell’s two-dimensional firing-rate map using a custom R script. For each cell, the firing-rate threshold was set to the 90th percentile of its rate map. Beginning with the highest-rate bin above this threshold, contiguous fields were expanded with a 4-connected flood-fill algorithm that included adjacent cardinal bins exceeding the threshold. Detection stopped when no unmasked bins remained above the 90th-percentile threshold, when the largest remaining above-threshold cluster contained fewer than 5 contiguous bins, or when the 60-field limit was reached. For each field, we calculated its area (number of bins × bin area in cm^2^), peak and mean firing rates, and firing-rate-weighted center of mass (in cm). For each cell, we also calculated the total number of detected fields and the mean in-field and out-of-field firing rates (the mean rate across all bins within detected fields and across all remaining valid bins, respectively). To quantify field traversals, the animal’s tracked position coordinates were binned onto the same spatial grid, and each position sample was assigned to its corresponding field ID. A traversal was counted whenever the animal moved from outside any field into a given field; trials that began inside a field counted as an initial entry.

For head-direction (HD) cells, firing fields were defined from each active cell’s directional tuning curve as all bins exceeding 80% of the cell’s peak firing rate that were circularly adjacent to at least one other above-threshold bin (excluding isolated single bins while wrapping around 0°/360°). From this mask, we computed the mean in-field and out-of-field firing rates.

#### Map and head direction stability

The map stability of each spatial neuron was calculated as the correlation between the two-dimensional matrices of two firing-rate maps. Within-trial map stability was calculated by comparing the last and second-last 10-minute segments of each open-field trial. Likewise, within-trial head-direction stability was calculated by correlating the polar plots from the last and second-last 10-minute segments of each trial.

#### Grid Score and grid property quantification

Grid scores were computed from the two-dimensional spatial autocorrelation matrices of each active cell’s firing rate map as described in Hafting et al., 2005^15^, excluding spatial lags with fewer than 20 overlapping bin pairs. Autocorrelation peaks were detected to identify the central peak and its six nearest surrounding peaks. An annular mask centered on the map was then applied to isolate the ring of surrounding peaks while excluding the central peak. This masked ring was rotated in 30° increments (30°, 60°, 90°, 120° and 150°) and correlated with the unrotated ring using Pearson’s correlation. Finally, the grid score was defined as the difference between the mean correlation at hexagonal-symmetry angles and the mean correlation at non-hexagonal angles:

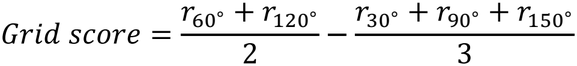

From the central peak and its 6 closest neighbors, we also extracted grid spacing (mean distance from the central peak to the 6 surrounding peaks) and grid orientation (the smallest angle in [0°, 360°) from the central peak to a surrounding peak).

#### Border score

The border score was adapted from Solstad et al. (2008)^16^ and calculated using the following formula:

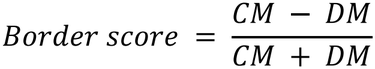

Bins in the firing-rate map with firing rates above 20% of the map’s maximum were classified as high-firing-rate bins. CM is the proportion of these bins located directly along a wall of the open field. For each high-firing-rate bin, the distance to its nearest wall was determined. DM is the mean nearest-wall distance across these bins, weighted by each bin’s firing rate. DM was normalized by the maximum possible nearest-wall distance in the firing-rate map, giving it a range of 0 to 1.

#### Head direction score

To identify head direction cells, the mean resultant vector length from polar plots comparing cell spiking with the angular direction of the animal’s head was calculated. We divided the number of spikes in each one-degree angular bin by the time spent in that bin. These values were used to generate polar plots, from which we calculated the mean angle and mean resultant length of head-direction-modulated firing.

#### Spatial information score

The spatial information score^133^ was calculated using the following function:

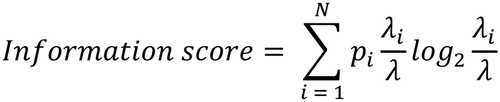

Where p_i_ is the occupancy probability of bin i in the firing rate map, λ_i_ is the firing rate of bin i, and λ is the mean firing rate of the neuron.

#### Cell-type classification

Isolated neurons were first divided into putative FS neurons (mean firing rate ≥ 5.0 Hz in any open-field trial, trough-to-peak latency ≤ 0.4 ms, and spike asymmetry ≥ 0.1; or mean firing rate > 8 Hz in any open-field trial). The remaining neurons were initially classified as non-FS neurons. For MEC and CA1 recordings, neurons were then assigned to spatially selective groups. In the MEC, cells were classified hierarchically as grid cells (grid score > 95th percentile of the shuffled distribution), border cells (border score > 95th percentile of the shuffled distribution), head direction cells (head direction score ≥ 0.3), or aperiodic spatial cells (information score > 95th percentile of the shuffled distribution); all remaining cells were classified as unclassified. For CA1 recordings, place cells were defined as having an information score > 95th percentile of the shuffled distribution, and the remaining cells were classified as unclassified. The unclassified neurons were not included in further analysis. For each neuron, position data were shuffled 500 times, and the corresponding score was calculated for each iteration, yielding a distribution of randomly generated values. A neuron was considered spatial if its unshuffled value exceeded the 95th percentile of the randomly generated values for each metric. To be classified as spatially selective, cells had to meet the relevant conditions in at least two trials.

#### Behavioral quantification for *in vivo* recordings

Locomotor activity was quantified for each trial from tracked animal positions and instantaneous running speeds. Total distance traveled (m) was calculated as the cumulative Euclidean displacement between consecutive valid position samples 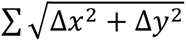. Overall mean speed (cm/s) was computed across all valid speed samples, and total trial duration (s) was defined as the time elapsed between the first and last valid speed samples. To separate active exploration from immobility, each trial was partitioned into locomotion intervals (running speed between 2 and 75 cm/s) and rest intervals (running speed between 0 and 2 cm/s). From these segmented bouts, we extracted total time spent in locomotion, mean locomotor speed (mean instantaneous speed restricted to locomotion intervals), and the number of stops (end of locomotion bouts). Alcohol did not affect the average speed of the mice while they were moving. However, the total distance covered, and the amount of time spent moving decreased (Figure S2).

#### Speed-related analysis

For all speed-related analyses, instantaneous firing rates (IFRs) were computed for each neuron by binning spikes at 1 ms resolution and convolving the spike count array with a Gaussian kernel (*SD* = 1000 ms). The kernel width was chosen based on the findings from Dannenberg et al.^84^

##### Speed score

Speed scores were calculated for fast-spiking interneurons as the Pearson correlation between running speed and IFR^81^, with the smoothed IFR integrated over 25 ms windows and converted to Hz. Chance levels were determined via a shuffling procedure (*n* = 500) in which the speed vector was shifted by at least 20 s. Cells were classified hierarchically: neurons exceeding the 95th percentile of the shuffled distribution in at least two trials were classified as positively modulated speed cells, followed by negatively modulated speed cells (< 5th percentile in at least two trials), and finally non-speed-modulated cells.

##### Speed decoding analysis

For decoding, the method from Kropff et al. (2015)^81^ was used, with the key difference being that the decoder was applied at the single-cell level rather than to many co-recorded cells. Specifically, smoothed IFRs were sampled in 1 s windows, restricted to epochs with running speeds between 2 and 30 cm/s, and independently *z*-scored within the baseline trial and the second trial (analyzed after a 10 min offset). For each neuron, a simple linear regression model was trained on the first 70% of the baseline trial to predict running speed from *z*-scored IFR. Within-trial decoding was evaluated on the remaining 30% of the baseline trial, whereas cross-trial decoding was evaluated by applying the baseline-trained model to the second trial. To ensure equal sample sizes, test sets were matched in length by taking the final *N* samples of the longer segment. Decoding accuracy was quantified as the Pearson correlation (*r*) between predicted and actual running speed.

#### Functional classification of speed cells

##### Speed-Tuning Modeling and Variance Partitioning

The previously computed IFR spikes, binned at 1 ms resolution, smoothed with a 1 s Gaussian kernel, and sampled at 25 ms intervals, were paired with the animal’s corresponding instantaneous running speed. Analyses were limited to locomotion epochs with speeds between 2 and 30 cm/s.

##### Linear and Saturating Exponential Model Fitting

To characterize the relationship between firing rate and running speed (*v*), two parametric models were fit to each neuron’s IFR time series by minimizing the sum of squared errors (SSE; least-squares estimation under a Gaussian error assumption) using the Nelder–Mead optimization algorithm based on the method described in Hinman et al., 2016^62^:

<u>Linear model:</u>

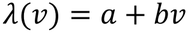

where *a* is the intercept and *b* is the slope.

<u>Saturating exponential model:</u>

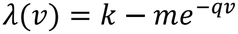

where *k* is the asymptotic firing rate, *m* is the firing-rate dynamic range, and *q* is the saturation rate constant. Parameter combinations yielding non-positive or non-finite predicted rates were penalized during optimization.

##### Model Comparison

Nested *F*-tests evaluated whether each model significantly outperformed a constant (uniform) null model (*df* = 1, equal to the cell’s mean IFR) and whether the saturating exponential model (*df* = 3) provided a statistically significant improvement over the linear model (*df* = 2). For any pair of nested models with residual sums of squares *RSS*_1_ (simpler model, *df*_1_) and *RSS*_2_ (more complex model, *df*_2_) across *n* time bins, the *F*-statistic was computed as:

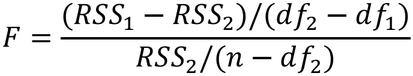

and converted to a *p*-value using the *F*-distribution with (*df*_2_ − *df*_1_, *n* − *df*_2_) degrees of freedom.

##### Variance Partitioning, Goodness of Fit, and Signal-to-Noise Ratio

For each neuron and model, total firing-rate variability was quantified by the total sum of squares, 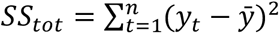, and unexplained variability by the residual sum of squares, 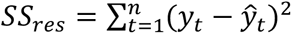, yielding the coefficient of determination *R*^2^ = 1 − *SS_res_*/*SS_tot_*.

Using this decomposition, the total sample variance of the IFR 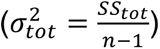 was partitioned into two additive components:

<u>Signal variance</u> (firing-rate variance explained by running speed):

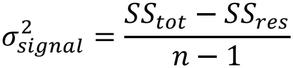

<u>Noise variance</u> (residual firing-rate variance not accounted for by running speed):

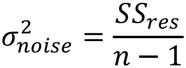

From these components, the signal-to-noise ratio was defined as 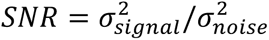.

##### Functional speed cell classification

Each positively speed-modulated neuron was fit with both a linear model and a saturating exponential model described above. To determine whether the saturating exponential model provided a significantly better description of the data than the linear model, the two models were compared using a nested F-test, with a significance threshold of *alp*ℎ*a* = 10^−4^ applied to all model fits and comparisons. Within each trial, a neuron was classified as saturating exponential if both the saturating exponential fit *p* < 10^−4^ and the nested model comparison (*p* < 10^−4^) were statistically significant. A neuron was classified as linear if the linear fit was significant (*p* < 10^−4^) and either the saturating exponential fit was not significant (*p* ≥ 10^−4^), or the nested comparison showed no significant improvement over the linear model (*p* ≥ 10^−4^). Neurons meeting neither criterion were left unclassified for that trial. For subsequent analyses of speed-coding fidelity and variance partitioning (R^2^, signal-to-noise ratio, signal variance, and noise variance), the dataset was restricted to positively speed-modulated neurons that were consistently classified as saturating exponential in both Pre1 and Post1 trials.

#### Theta Rhythmicity Quantification

To quantify theta rhythmicity, instantaneous firing rates (IFRs) were computed for each neuron at 1 ms resolution (*F_s_* = 1000*Hz*) and smoothed with a 5 ms Gaussian kernel. Power spectral density was estimated from each neuron’s IFR time series using a spectrogram (specgram, “signal” package in R) with a window length of 8,192 samples (≈ 8.19 s, frequency resolution ≈ 0.12 Hz) and 50% overlap, and power (|*S*|^2^) was averaged across all time windows.

The resulting power spectrum was restricted to 0.5 − 30*Hz* and parameterized using the FOOOF (Fitting Oscillations and One Over F) algorithm in Python to separate periodic oscillatory peaks from the aperiodic (1/*f*-like) background^58^. Models were fit using the knee aperiodic mode, allowing up to 3 peaks with peak width limits of 1 − 6*Hz* and a minimum peak height of 0.1. Oscillatory peaks falling within the theta band (5 − 12*Hz*) with an amplitude ≥ 0.1 above the aperiodic fit were extracted; if multiple peaks were detected within this range, the peak with the highest amplitude was selected. From this peak, each cell’s theta frequency (center frequency in Hz), theta amplitude (peak height above the aperiodic component), and theta bandwidth (Hz) were recorded.

#### Mean resultant vector length and preferred theta phase

Signals from each tetrode with detectable single units were bandpass-filtered in the theta (6–12 Hz) and delta (2–4 Hz) frequency ranges, and the instantaneous theta phase of each spike was extracted during epochs with a theta/delta power ratio > 2, following Allen et al., 2011^55^. To quantify the extent to which single-cell firing was modulated by the LFP theta rhythm, the length of the mean resultant vector was calculated from each neuron’s distribution of spike phases across the LFP theta cycle. A neuron’s preferred phase was defined as the circular mean of the phases of its action potentials.

#### Spike Time Tiling Coefficient (STTC)

Pairwise firing synchrony between simultaneously recorded neurons was quantified using the Spike Time Tiling Coefficient (STTC)^85^, which measures correlated firing independently of firing rate. For each unordered pair of neurons (*A* and *B*) within a given trial, STTC was computed as:

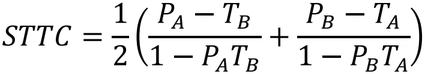

where *P_A_* is the proportion of spikes from neuron *A* occurring within ±*Δt* of any spike from neuron *B*, and *T_A_* is the proportion of the total trial duration covered by the union of ±*Δt* windows around all spikes of neuron *A* (clipped to the trial boundaries), with *P_B_* and *T_B_* defined symmetrically. Pairs in which either neuron was silent during a trial were excluded. Based on differences in firing sparseness across cell types, a coincidence window of *Δt* = 25*ms* was used for FS–FS and FS–excitatory pairs, whereas *Δt* = 250*ms* was used for excitatory–excitatory pairs.

#### Weighted Permutation Entropy

To quantify multiscale signal complexity while accounting for amplitude fluctuations, weighted permutation entropy (WPE) was computed from a representative recording channel per brain region (MEC or CA1) for both the open field trials. Raw electrophysiological signals (sampled at 20 kHz) were downsampled to 500 Hz using polyphase filtering (scipy.signal.resample_poly). Multiscale WPE was calculated in Python using the ‘ordpy’ package with an embedding dimension of *d* = 4 across embedding delays of *τ* = 1,2,3,4, and 5 samples, corresponding to timescales of 2, 4, 6, 8, and 10 ms. Unlike standard permutation entropy, WPE weights each ordinal pattern by the variance of its corresponding signal segment, making the measure sensitive to both temporal structure and changes in signal amplitude.

#### Spectral Shannon Entropy

To quantify the broadband complexity and spectral flatness of the LFP, normalized spectral Shannon entropy was computed in R for each trial from the power spectrum (*S*) of the representative channel per brain region (MEC or CA1). Non-finite frequency and power values were removed, and the power spectrum was linearly interpolated onto an evenly spaced frequency grid spanning the full frequency range of the spectrum (0.5-150 Hz). Power values were constrained to be non-negative and normalized to form a probability distribution over frequency:

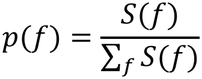

Spectral Shannon entropy (*H*, in bits) was then computed across all frequency bins with *p*(*f*) > 0:

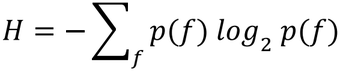

Finally, *H* was normalized to the [0,1] interval by dividing by the maximum possible entropy for *N* frequency bins, *H_norm_* = *H*/*log*_2_ (*N*), where values approaching 0 indicate power concentrated in a narrow oscillatory band and values approaching 1 indicate a flat, noise-like power distribution across frequencies.

#### LFP Theta Oscillations and Aperiodic Exponent Analysis

##### LFP Preprocessing and Multitaper Spectrogram

For MEC, CA1, and mPFC, analysis was performed on the representative channel with the highest theta–delta ratio. Raw LFP signals (sampled at 20 kHz) were downsampled to 500 Hz, mean-subtracted, and linearly detrended. Time-resolved power spectrograms were computed in MATLAB using the Chronux multitaper method ‘mtspecgramc’ across 0.5–150 Hz with a 30 s sliding window, 1 s step size, time–bandwidth product TW=6, and K=11 Slepian tapers. Line noise at 50 Hz (50±0.5 Hz) was removed from each time bin by linear interpolation across adjacent frequencies.

##### Time-Resolved Spectral Parameterization

Each 1 s spectrogram slice was linearly interpolated onto an evenly spaced frequency grid and parameterized in Python using specparam (FOOOF) to separate periodic oscillatory activity from the aperiodic (1/f) background^58^. Models were fit in fixed aperiodic mode with peak width limits of 1–30 Hz, up to 6 peaks, and a minimum peak height of 0.1. For each time bin, we extracted the aperiodic exponent (the 1/f slope), theta frequency (center frequency of the highest-amplitude peak within 6–12 Hz exceeding an amplitude of 0.1), and theta power (mean power across 6–12 Hz in the flattened spectrum, defined as the modeled spectrum minus the aperiodic fit).

##### Trial-Level Averages and Speed Modulation

Tracked running speed was averaged into 1 s bins aligned to the spectrogram timestamps and merged with the time-resolved spectral estimates. Trial-level mean theta frequency, mean theta power, and mean aperiodic exponent were computed across all valid time bins in each trial. To quantify speed modulation during locomotion, analyses were restricted to 1 s bins with mean running speeds between 2 and 30 cm/s. For each metric (theta frequency, theta power, and aperiodic exponent), simple linear regression against running speed was computed to extract the slope and intercept, alongside the Pearson correlation (r) with running speed.

#### LFP Theta Bout Autocorrelation and Phase Coherence Decay

##### LFP Preprocessing and Running Bout Extraction

For each brain region (MEC, CA1, or mPFC), raw LFP signals (20 kHz) from the same representative channel as above were extracted. Signals were downsampled to 1 kHz using polyphase filtering (scipy.signal.resample_poly), notch-filtered at 50 Hz (*Q* = 30), high-pass filtered at 0.1 Hz (4th-order zero-phase Butterworth), and mean-subtracted. Tracked running speed was linearly interpolated to the 1 kHz LFP sampling grid, and contiguous locomotion bouts were defined as epochs with running speed ≥ 2 cm/s lasting at least 2.5 s.

##### LFP Autocorrelation and Oscillatory Decay Time Constant

For each running bout, the unbiased, normalized autocorrelation function (ACF) was computed up to a maximum lag of 1000 ms. To separate fast aperiodic decay from sustained rhythmicity, each bout’s ACF was fit via nonlinear least squares (scipy.optimize.curve_fit) with a composite exponential and damped-cosine model:

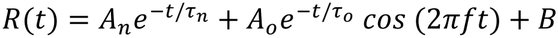

where *A_n_* and *τ_n_* represent the amplitude and decay time constant of the fast aperiodic component (*τ_n_* ∈ [1,150]*ms*), *A_o_*, *τ_o_*, and *f* represent the amplitude, oscillatory decay time constant (*τ_o_* ∈ [20,2500]*ms*), and frequency (*f* ∈ [3,14]*Hz*) of the rhythmic component, and *B* is a baseline offset. From each fit, we also computed the oscillation quality factor *Q* = *πfτ_o_* (with *τ_o_* in seconds). Only bouts with goodness of fit *R*^2^ ≥ 0.7 were retained; among these, bouts with a fitted frequency *f* ≥ 6.0*Hz* were classified as theta bouts.

##### Theta Phase Autocorrelation (PLV) and Phase Decay Time Constant

To isolate phase stability independently of amplitude fluctuations, each valid bout was bandpass-filtered in the theta band (6 − 12*Hz*, 4th-order zero-phase Butterworth) and Hilbert-transformed to extract instantaneous phase *φ*(*t*). Phase autocorrelation was quantified across lags *Δt* up to 1000 ms using the phase-locking value (PLV):

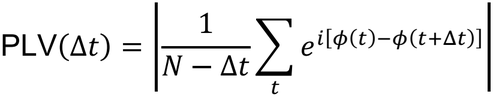

The resulting PLV decay curve was fit with a single exponential function, 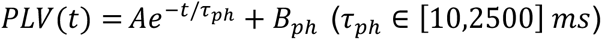, to extract the theta phase decay time constant (*τ_p_*_ℎ_), retaining fits with *R*^2^ ≥ 0.7. All bout-level metrics (such as mean running speed) were averaged per trial across theta bouts (*f* ≥ 6.0*Hz*).

#### Statistical Analysis

Statistical analysis for all behavioral experiments was performed in the GraphPad Prism software. For all electrophysiological experiments, statistical comparisons were performed in R using a Difference-in-Differences (DiD) framework implemented via robust linear mixed-effects models (rlmer, robustlmm package). Robust mixed-effects modeling was chosen to enable parametric inference while accounting for nested data structures, continuous covariates, and potential outliers or heavy-tailed residual distributions without excluding data points. For single-region or single-cell-type analyses, models included fixed effects for trial (baseline vs. post-injection), injection condition (alcohol vs. saline, with saline as the reference level), and their interaction (trial×injection), alongside relevant behavioral or physiological covariates (e.g., mean running speed or firing rate). For cross-regional comparisons (e.g., MEC, CA1, and MS), models were extended to a three-way interaction (trial×injection×region), allowing covariate slopes to vary by region. In most models, random intercepts were included for both animal (mouseID) and individual neuron or session (uniqueID/session) to account for repeated measurements across trials and the nesting of cells/sessions within mice. Estimated marginal means (EMMs), 95% confidence intervals, and planned contrasts were extracted using the emmeans package (with model parameter p-values obtained via parameters). Specifically, we evaluated baseline group differences, within-group pre-to-post trial changes (Δtrial), DiD treatment effects comparing alcohol- versus saline-induced changes (ΔtrialΔinjection), and for multi-region models pairwise Difference-in-Difference-in-Differences (DiDiD) contrasts comparing drug effects across regions. All statistical tests were two-tailed, with significance defined as *p* < 0.05 (∗ *p* < 0.05, ∗∗ *p* < 0.01, ∗∗∗ *p* < 0.001). While all observations were retained in the statistical models, difference distributions shown in violin plots were trimmed to 1.5×IQR solely for visual clarity. The detailed structure of each statistical test for all the results is available in Table S1. Full model summary tables (Table S1, generated via sjPlot::tab_model) report unadjusted Wald estimates, 95% CIs, and *p*-values for fixed-effect terms. For multi region models, pairwise regional DiDiD contrasts (and their corresponding 95% CIs and *p*-values reported in the figure legends and forest plots) were Tukey-adjusted for multiple comparisons in emmeans.

## Acknowledgements

We thank Daniel Durstewitz and Sámuel Szajbély for analytical and computational input, and Tahir Mehmood, Ulrike Amtmann, Hanan Sakeer, Justina Jüttner, and Yun-Lu Lai for technical assistance. We thank the Light Microscopy Core Facility at the German Cancer Research Center (DKFZ), Heidelberg, Germany, for providing imaging equipment, training, and technical support. This work was funded by the Advanced ERC grant (project ID 101142587) and SFB Transregio 384, and the Hector Foundation for H.M., the starting ERC grant (project ID 101117791) and DFG Emmy Noether Program grant 469030888 for M.I.S., and by a DAAD PhD fellowship for D.C. The graphical abstract was created in BioRender (https://BioRender.com/mdmyiw2).

## Author contributions

Conceptualization: D.A.A.M., D.C., and H.M.;

Electrophysiological experimentation: D.C., B.T., N.B., and M.I.S.;

Behavior experimentation: D.A.A.M.;

Analysis: D.C. and D.A.A.M.;

Writing: D.C, D.A.A.M., and H.M.;

Supervision of the project: D.A.A.M., M.I.S., and H.M.;

Funding acquisition: D.C., M.I.S., and H.M.;

---

**Figure S1.**
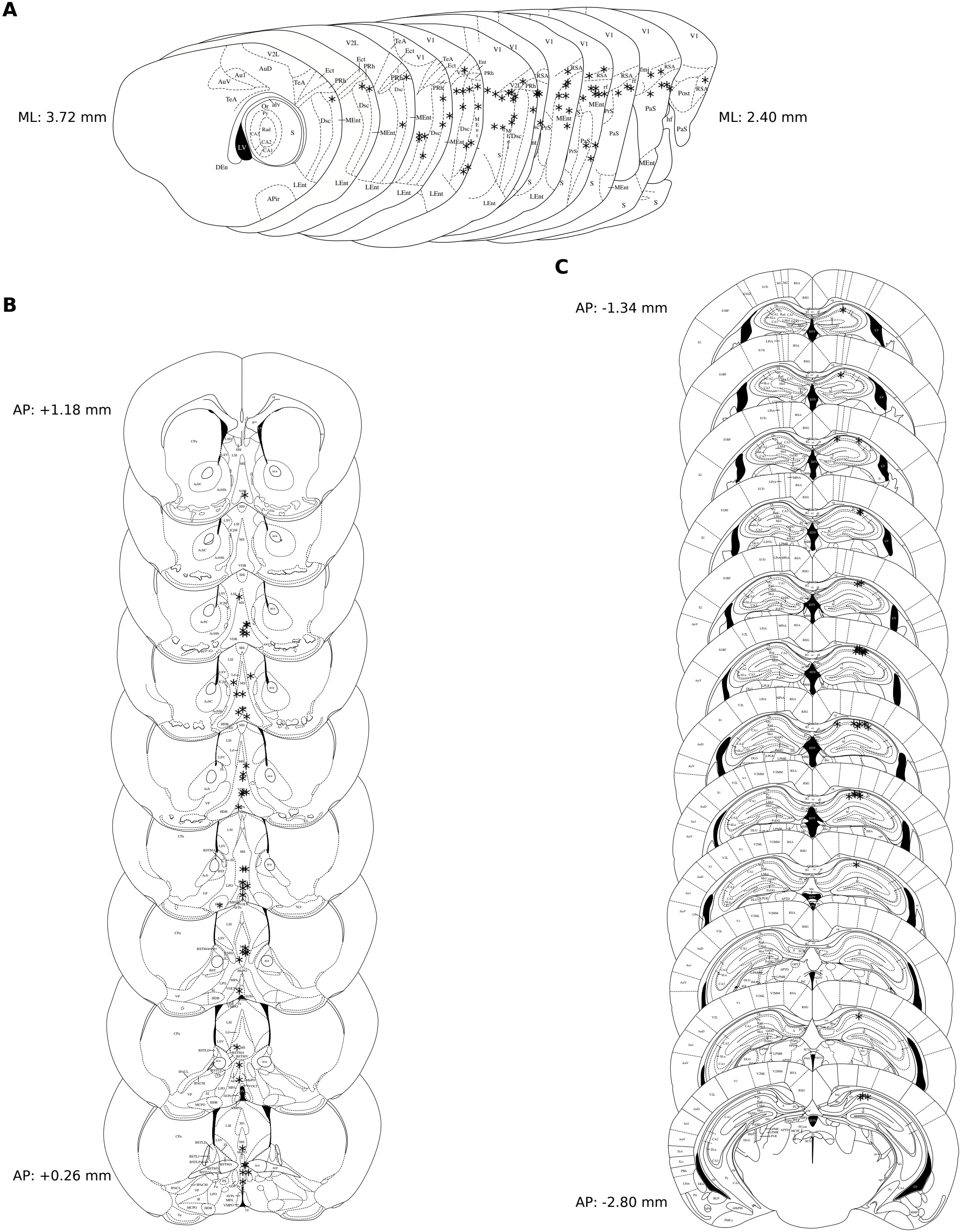
Histological verification of tetrode locations in MEC, CA1, and MS, related to Figure 1. Approximate locations of tetrode track tips (asterisks) aggregated across all mice used for *in vivo* recordings, overlaid on schematics adapted from the Paxinos and Franklin mouse brain atlas. **(A)** Sagittal sections from lateral to medial (mediolateral [ML]: 3.72 to 2.40 mm) showing tetrode tip locations in the medial entorhinal cortex (MEC). **(B)** Coronal sections from anterior to posterior (anteroposterior [AP]: +1.18 to +0.26 mm relative to bregma) showing tetrode tip locations in the medial septum (MS). **(C)** Coronal sections from anterior to posterior (AP: −1.34 to −2.80 mm relative to bregma) showing tetrode tracks passing through the hippocampal CA1 region.

**Figure S2.**
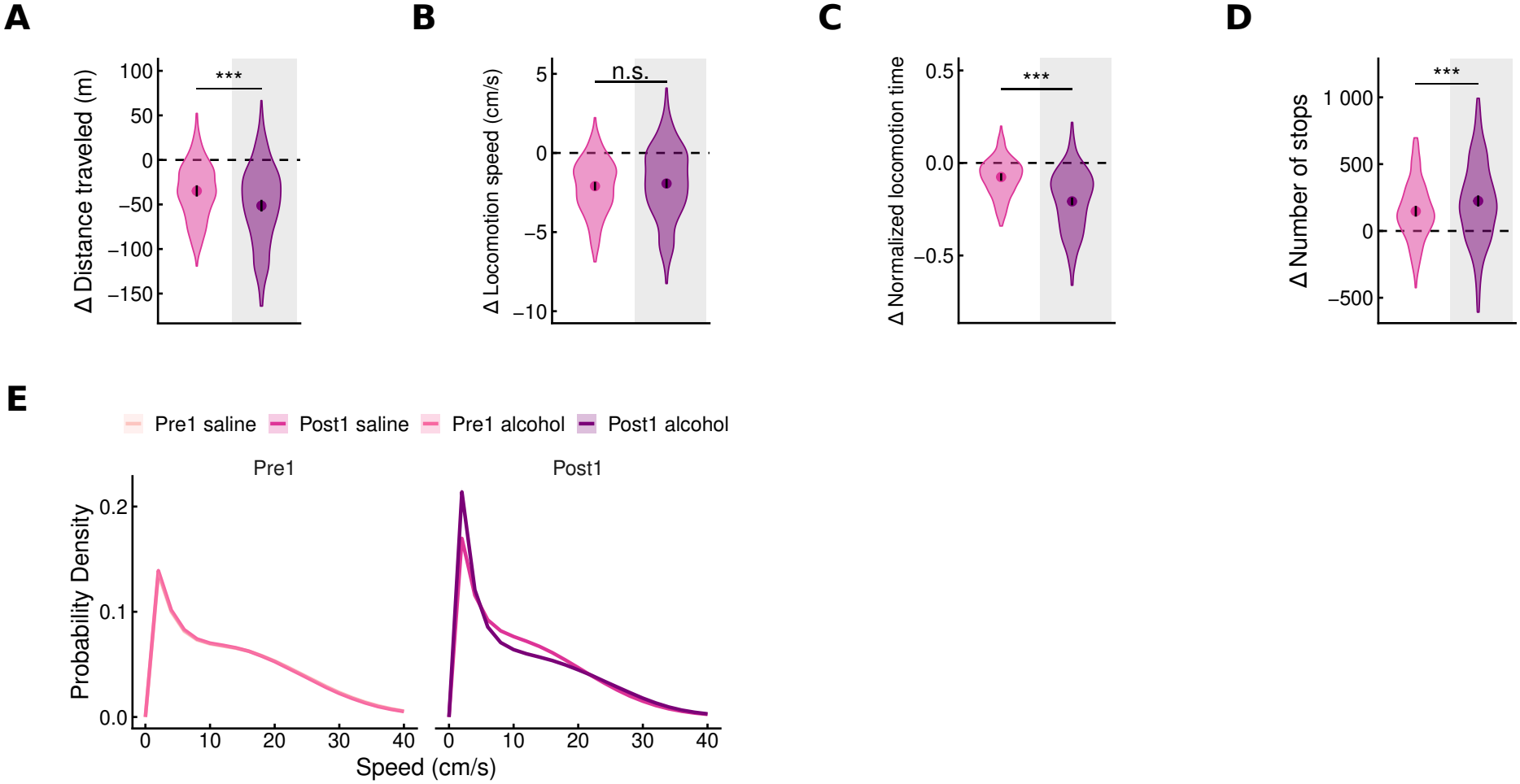
Alcohol reduces locomotion and increases movement interruptions without changing average speed, related to Figure 1. **(A)** Mice cover less distance after alcohol administration (β = −16.57, 95% CI [−22.92, −10.22], p < 0.001). **(B)** The average speed of animals while moving (locomotion defined as movement with speed > 2 cm/s) does not change significantly after alcohol administration (β = 0.16, 95% CI [−0.11, 0.44], p = 0.236). **(C)** Mice spend less time moving (β = −0.13, 95% CI [−0.15, −0.11], p < 0.001). Normalized locomotion time is defined as locomotion time / total trial time. **(D)** Mice make more starts and stops after alcohol administration, indicating more fragmented movement (β = 76.91, 95% CI [36.68, 117.14], p < 0.001). **(E)** Speed distributions of mice before (Pre1) and after (Post1) saline and alcohol injection, averaged across all recorded mice. Baseline trial speed distributions overlap, whereas post-injection trial distributions highlight differences between saline and alcohol sessions. Probability density increases at lower speeds after alcohol relative to saline, indicating that mice rest more. Probability decreases at intermediate speeds (5–20 cm/s) and increases again at higher speeds (≥20 cm/s) after alcohol relative to saline. Violin plots show Post1–Pre1 distributions for saline (cerise) and alcohol (plum), excluding outliers. Gray background indicates alcohol sessions. Solid dots show EMM; vertical lines on top denote 95% CI. *p < 0.05, **p < 0.01, ***p < 0.001; n.s., not significant. We used robust linear mixed-effects models for all analyses, of the form: variable ∼ trial*injection + (1|mouseID) + (1|session). Sample sizes (saline/alcohol sessions): 489/454 (N = 40 mice).

**Figure S3.**
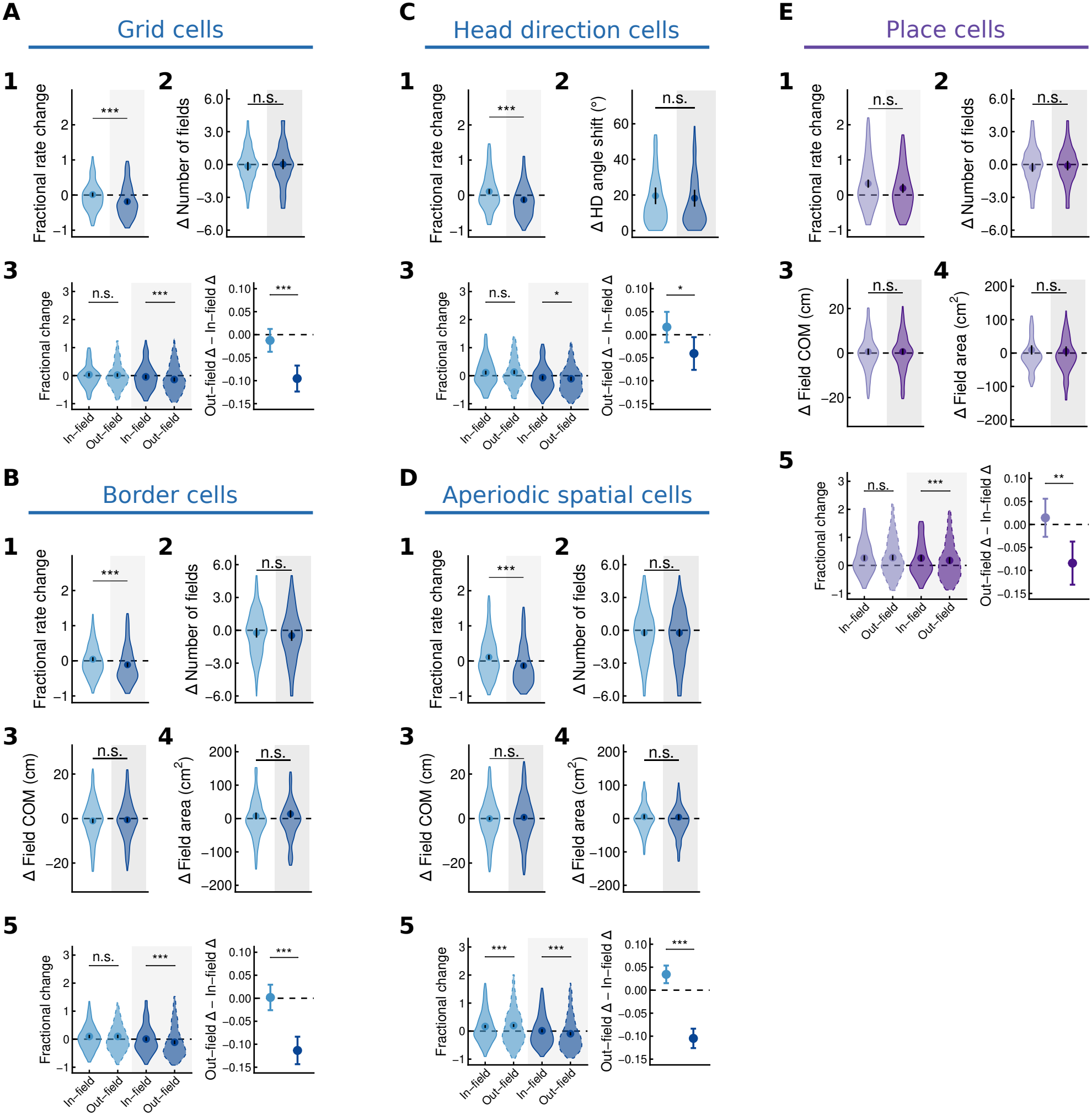
Alcohol reduces firing rates across spatial cell types without affecting tuning properties, while causing greater suppression of out-of-field spikes relative to in-field spikes, related to Figure 2. **(A1)–(E1)** Fractional mean firing rate change decreases after alcohol relative to saline in all MEC spatial cell types (Fractional_rate_change ∼ injection + speed_change + (1|mouseID)): grid (**A1:** β = −0.20, 95% CI [−0.28, −0.11], p < 0.001), border (**B1:** β = −0.16, 95% CI [−0.24, −0.07], p < 0.001), head direction (**C1:** β = −0.24, 95% CI [−0.34, −0.14], p < 0.001), aperiodic spatial (**D1:** β = −0.24, 95% CI [−0.32, −0.17], p < 0.001); but not in place cells (**E1:** β = −0.13, 95% CI [−0.28, 0.02], p = 0.089), although a trend is observed. **(A2), (B2), (D2), (E2)** Number of fields does not change in spatially tuned cells following alcohol administration (Num_fields ∼ trial*injection + spatial coverage + speed + (1|mouseID) + (1|uniqueID)): grid (**A2:** β = 0.19, 95% CI [−0.21, 0.60], p = 0.356), border (**B2:** β = −0.25, 95% CI [−0.69, 0.19], p = 0.269), aperiodic spatial (**D2:** β = −0.02, 95% CI [−0.34, 0.31], p = 0.925), and place cells (**E2:** β = 0.16, 95% CI [−0.22, 0.53], p = 0.406). **(A3), (B5), (C3), (D5), (E5)** Fractional rate change reduction is greater in the out-of-field relative to in-field spikes following alcohol injection across all spatial cell types (Fractional_change ∼ zone*injection + speed_change + spatial_coverage_change + (1|uniqueID)): grid (**A3:** β = −0.08, 95% CI [−0.12, −0.05], p < 0.001), border (**B5:** β = −0.12, 95% CI [−0.16, −0.07], p < 0.001), head direction^↡^ (**C3:** β = −0.06, 95% CI [−0.11, −0.01], p = 0.021), aperiodic spatial (**D5:** β = −0.14, 95% CI [−0.17, −0.11], p < 0.001), and place cells (**E5:** β = −0.10, 95% CI [−0.16, −0.04], p = 0.002). Violin plots showing the fractional rate change distributions in in-field and out-of-field across saline and alcohol sessions (left). Direct comparison of rate change in out-of-field and in-field for saline and alcohol sessions (right). ^↡^Excluding spatial coverage as a covariate. **(B3)–(B4), (D3)–(D4), (E3)–(E4)** Field properties, location and area, remain unchanged for border, aperiodic spatial and place cells (Field_COM ∼ trial*injection + field_traversals + speed + (1|fieldID); Mean_field_area ∼ trial*injection + speed + spatial_coverage + (1|mouseID) + (1|uniqueID)): field center of mass: border (**B3**: β = 0.45, 95% CI [−0.42, 1.32], p = 0.312); aperiodic spatial (**D3**: β = 0.61, 95% CI [−0.00, 1.22], p = 0.052); place (**E3**: β = 0.03, 95% CI [−1.11, 1.18], p = 0.955) and mean field area: border (**B4**: β = 5.98, 95% CI [−4.01, 15.97], p = 0.240); aperiodic spatial (**D4**: β = −1.42, 95% CI [−8.22, 5.39], p = 0.683); place (**E4**: β = −4.30, 95% CI [−17.00, 8.40], p = 0.506). **(C2)** Preferred head direction angle (Absolute_HD_angle_shift ∼ injection + MFR_change + speed_change + (1|mouseID)) does not change following alcohol administration relative to saline (β = −1.34, 95% CI [−3.88, 1.21], p = 0.302). Violin plots show Post1–Pre1 ((Post1–Pre1)/Pre1 for fractional rate change) distributions for saline (light) and alcohol (dark), excluding outliers. MEC: blue; CA1: violet. Gray background indicates alcohol sessions. Solid dots show EMM; vertical lines on top denote 95% CI. *p < 0.05, **p < 0.01, ***p < 0.001; n.s., not significant. We used robust linear mixed-effects models throughout. Sample sizes (saline/alcohol neurons; N mice): grid 256/203 (N = 21), border 365/313 (N = 24), head direction 248/215 (N = 20), aperiodic spatial 718/598 (N = 25), place 227/174 (N = 12). Field-COM analysis (saline/alcohol fields; N mice): border 1128/941 (N = 24), aperiodic spatial 2514/1968 (N = 25), place 660/492 (N = 12).

**Figure S4.**
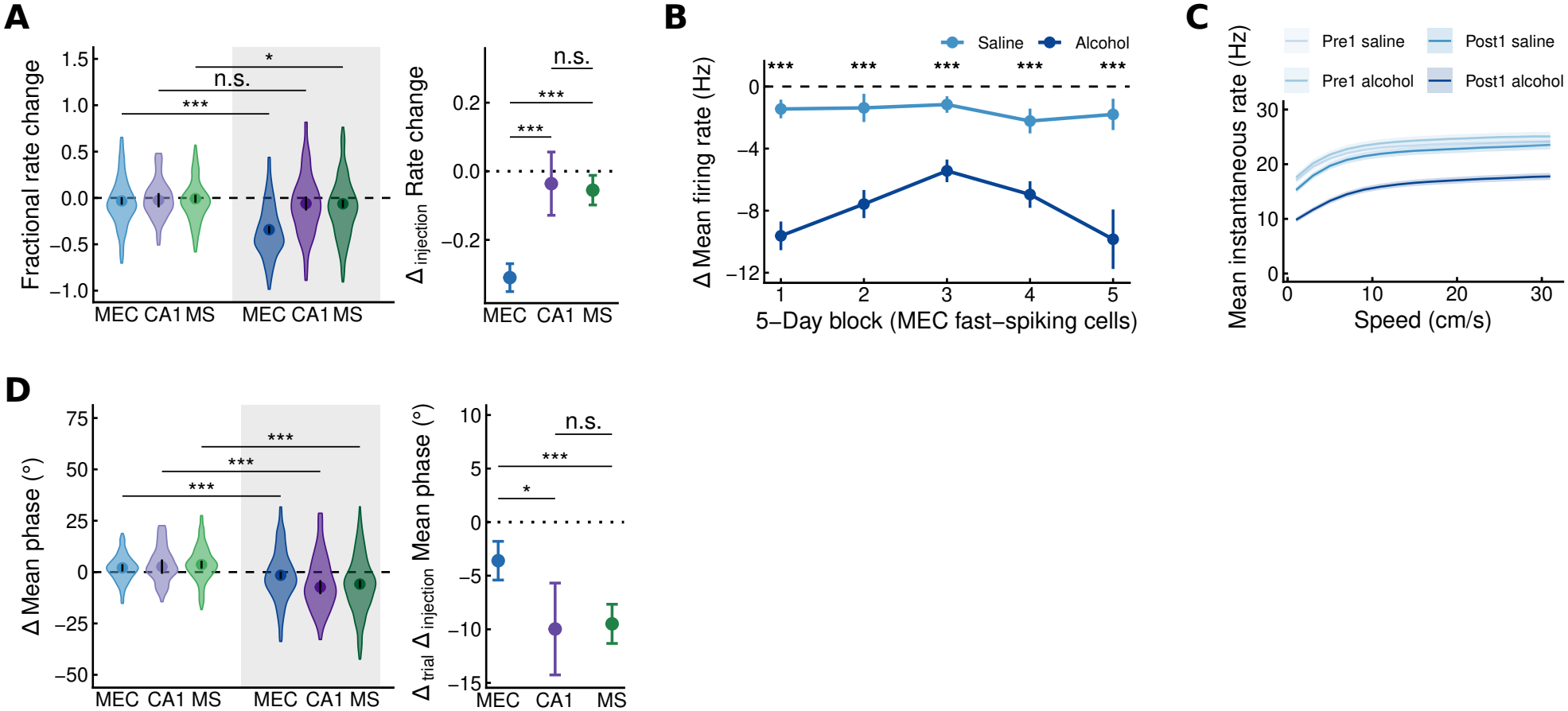
Alcohol suppresses the firing rate of MEC fast-spiking cells, and the suppression is maintained over time and is speed-independent, related to Figure 3. **(A)** Fractional rate change (Fractional_rate_change ∼ injection*region + speed_change*region + (1|mouseID)) in fast-spiking cells decreases in MEC and MS, but not in CA1 after alcohol relative to saline: MEC (β = −0.31, 95% CI [−0.35, −0.27], p < 0.001), CA1 (β = −0.04, 95% CI [−0.13, 0.06], p = 0.444) and MS (β = −0.06, 95% CI [−0.10, −0.01], p = 0.012) (left). The greatest alcohol-induced suppression is observed in MEC: MEC vs CA1 (β = −0.27, 95% CI [−0.37, −0.17], p < 0.001) and MEC vs MS (β = −0.25, 95% CI [−0.31, −0.20], p < 0.001), and no difference is observed between CA1 and MS (β = 0.02, 95% CI [−0.08, 0.12], p = 0.929) (right). Sample sizes (saline/alcohol neurons; N mice): MEC: 460/476 (N=26), CA1: 93/93 (N=12), MS: 426/405 (N=13). **(B)** Alcohol reliably suppresses the MEC fast-spiking cell firing rate (Firing_rate_change ∼ injection * block_factor + (1|mouseID)) relative to saline over time. Each dot shows the mean firing rate change (saline: light blue, alcohol: dark blue) across 5 consecutive sessions, with the vertical lines denoting the standard error of the mean (sem). Alcohol sessions show significantly reduced rates compared to saline overall (χ²(1) = 113.03, *p* < 0.001), and this reduction does not change over time (χ²(4) = 3.46, *p* = 0.485). Each consecutive 5-day block exhibits a statistically significant difference between saline and alcohol session rate change: Block1 (β = −6.91, 95% CI [−8.45, −5.37], p < 0.001), Block2 (β = −6.33, 95% CI [−8.18, −4.48], p < 0.001), Block3 (β = −4.58, 95% CI [−6.86, −2.31], p < 0.001), Block4 (β = −5.09, 95% CI [−7.57, −2.61], p < 0.001), and Block5 (β = −6.12, 95% CI [−9.52, −2.71], p < 0.001). Sample size (saline/alcohol neurons; N mice): 410/445 (N = 26) **(C)** Speed-rate tuning curves of all MEC fast-spiking cells before (Pre1) and after (Post1) saline and alcohol injection. Alcohol reduced firing rates across speeds, as indicated by the downward shift in the tuning curve (Instantaneous_firing_rate ∼ injection * trial * speed + (1|uniqueID) + (1|mouseID)). Alcohol significantly reduced firing rate (β = −6.24, 95% CI [−6.64, −5.85], p < 0.001) but showed no significant speed dependence (β = −0.003, 95% CI [−0.02, 0.02], p = 0.805). Curves represent mean instantaneous firing rates across all fast-spiking cells, and translucent ribbons indicate SEM. Sample size (saline/alcohol neurons; N mice): 415/430 (N = 26) **(D)** The preferred theta phase (Signed_phase_shift ∼ injection*region + vector_length_change*region + number_of_spikes_within_cycle_change*region + speed_change*region + (1|mouseID)) decreases in fast-spiking neurons in MEC (β = −3.60, 95% CI [−5.40, −1.79], p < 0.001), CA1 (β = −9.97, 95% CI [−14.26, −5.69], p < 0.001), and MS (β = −9.49, 95% CI [−11.32, −7.66], p < 0.001) (left). MEC exhibits a smaller circular phase than CA1 (β = 6.37, 95% CI [0.81, 11.94], p = 0.020) and MS (β = 5.90, 95% CI [2.83, 8.96], p < 0.001); CA1 and MS do not differ (β = −0.48, 95% CI [−6.05, 5.09], p = 0.978) (right). We calculated signed phase shifts as the shortest circular distance between Pre1 and Post1 trial mean theta phases (bounded between −180° and +180°), where positive values indicate a phase delay and negative values indicate a phase advance. Sample sizes (saline/alcohol neurons; N mice): MEC: 456/467 (N=26), CA1: 77/77 (N=12), MS: 415/385 (N=13). Violin plots show Post1–Pre1 ((Post1–Pre1)/Pre1 for fractional rate change) distributions for saline (light) and alcohol (dark), excluding outliers. MEC: blue; CA1: violet; MS: green. Gray background indicates alcohol sessions. For the violin plots, solid dots show EMM; vertical lines on top denote 95% CI. *p < 0.05, **p < 0.01, ***p < 0.001; n.s., not significant. We used a robust linear mixed-effects model for all analyses. Pairwise comparisons with Holm correction were used to infer block difference estimates. Each 5-day block had cells from at least 4 different mice.

**Figure S5.**
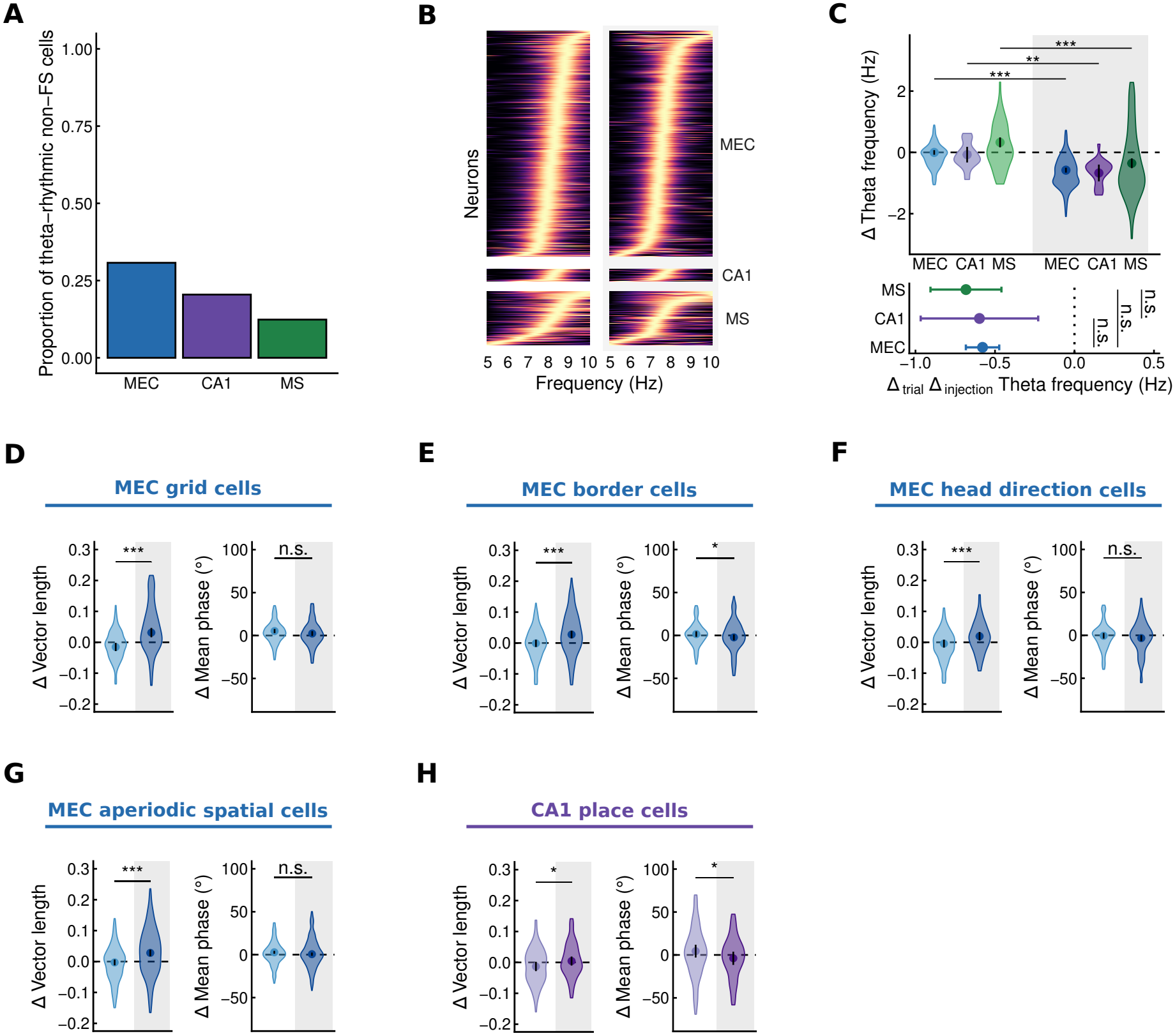
Alcohol reduces theta rhythmicity of non-fast-spiking cells across MEC, CA1, and MS, and increases phase-locking to the theta rhythm in spatially selective cells, related to Figure 3. **(A)** Proportion of theta-rhythmic non-fast-spiking cells (non-FS) across regions. **(B)** Sorted heat map of theta-rhythmic non-fast-spiking neurons across regions before and after alcohol administration. Each row shows the flattened spectrum of a neuron in a given trial. Spectra are normalized to a peak power of 1 to visualize shifts in theta peak frequency. Gray background indicates alcohol injection. Black, no power; yellow, peak power. **(C)** Theta frequency decreases after alcohol relative to saline across regions (Theta_frequency ∼ trial*injection*region + MFR*region + speed*region + (1|mouseID) + (1|uniqueID)): MEC (β = −0.58, 95% CI [−0.68, −0.47], p < 0.001), CA1 (β = −0.60, 95% CI [−0.97, −0.23], p = 0.002), and MS (β = −0.68, 95% CI [−0.91, −0.46], p < 0.001) (top). Theta frequency reduction following alcohol is similar across regions: MEC vs CA1 (β = 0.02, 95% CI [−0.44, 0.48], p = 0.994), MEC vs MS (β = 0.10, 95% CI [−0.19, 0.40], p = 0.685), CA1 vs MS (β = 0.08, 95% CI [−0.43, 0.60], p = 0.921) (bottom). Sample size (saline/alcohol non-fast-spiking neurons; N mice): MEC: 405/357 (N=19), CA1: 35/28 (N=11), MS: 82/85 (N=11). **(D)–(H)** (left) Mean vector length increases after alcohol compared with saline (Vector_length ∼ trial*injection + number_of_spikes_within_cycle + speed + (1|mouseID) + (1|uniqueID)) for all spatially selective neurons: grid (**D**: β = 0.05, 95% CI [0.03, 0.06], p < 0.001), border (**E**: β = 0.03, 95% CI [0.02, 0.04], p < 0.001), head-direction (**F**: β = 0.02, 95% CI [0.01, 0.04], p < 0.001), aperiodic spatial (**G**: β = 0.03, 95% CI [0.02, 0.04], p < 0.001), and place (**H**: β = 0.02, 95% CI [0.00, 0.03], p = 0.010). **(D)–(H)** (right) The preferred theta phase (Signed_phase_shift ∼ injection + vector_length_change + number_of_spikes_within_cycle_change + speed_change + (1|mouseID)) remains unchanged in most of the MEC spatial cells (grid (**D**): β = −2.85, 95% CI [−6.72, 1.02], p = 0.149; head direction (**F**): β = −2.70, 95% CI [−7.60, 2.20], p = 0.279; aperiodic spatial (**G**): β = −2.19, 95% CI [−4.81, 0.44], p = 0.102), but decreases in both MEC border cells (**E**: β = −3.82, 95% CI [−7.52, −0.13], p = 0.043) and CA1 place cells (**H**: β = −8.31, 95% CI [−15.80, −0.81], p = 0.030). We calculated signed phase shifts as the shortest circular distance between Pre1 and Post1 trial mean theta phases (bounded between −180° and +180°), where positive values indicate a phase delay and negative values indicate a phase advance. Violin plots show Post1–Pre1 differences for saline (light) and alcohol (dark), excluding outliers. MEC: blue; CA1: violet; MS: green. Gray background indicates alcohol sessions. Solid dots show EMM; vertical lines on top denote 95% CI. *p < 0.05, **p < 0.01, ***p < 0.001; n.s., not significant. We used robust linear mixed-effects models throughout. Sample sizes (saline/alcohol neurons; N mice): grid 240/193 (N = 20), border 319/267 (N = 23), head direction 206/182 (N = 19), aperiodic spatial 600/496 (N = 23), place 171/144 (N = 12).

**Figure S6.**
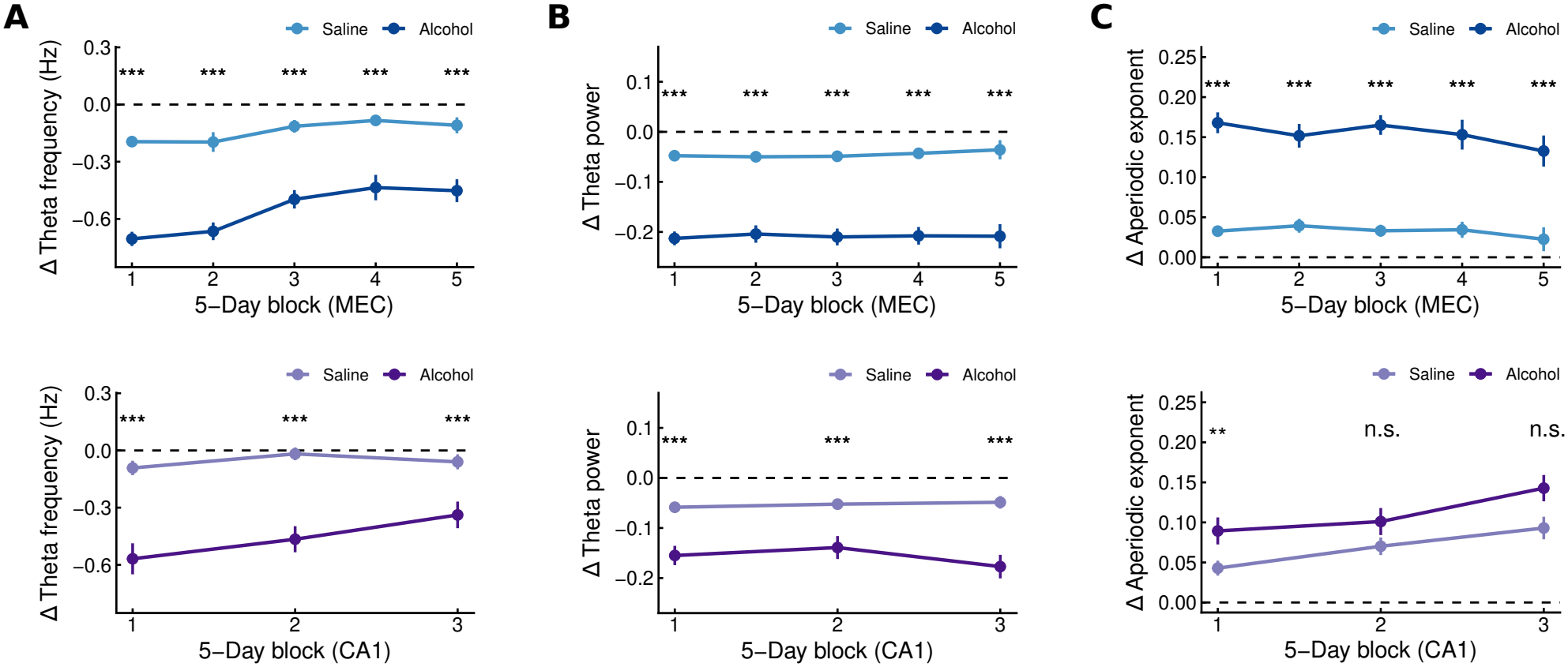
LFP metrics across time and regions, related to Figure 4. **(A)** Alcohol decreases MEC (top) and CA1 (bottom) theta frequency (Theta_frequency_change ∼ injection * block_factor + (1|mouseID)) relative to saline over time. The alcohol sessions have significantly reduced theta frequency compared to saline overall (MEC: χ²(1) = 306.77, *p* < 0.001; CA1: χ²(1) = 121.32, *p* < 0.001), and show significant interaction with time only in MEC (χ²(4) = 11.63, *p* = 0.020), but not in CA1 (χ²(2) = 4.29, *p* = 0.117). Each consecutive 5-day block exhibits a statistically significant difference between saline and alcohol session for both regions: [MEC: Block1 (β = −0.53, 95% CI [−0.60, −0.46], p < 0.001), Block2 (β = −0.50, 95% CI [−0.59, −0.42], p < 0.001), Block3 (β = −0.39, 95% CI [−0.49, −0.29], p < 0.001), Block4 (β = −0.35, 95% CI [−0.48, −0.23], p < 0.001), and Block5 (β = −0.36, 95% CI [−0.50, −0.23], p < 0.001); CA1: Block1 (β = −0.46, 95% CI [−0.56, −0.36], p < 0.001), Block2 (β = −0.50, 95% CI [−0.62, −0.37], p < 0.001), Block3 (β = −0.30, 95% CI [−0.45, −0.14], p < 0.001)]. **(B)** Alcohol reduces MEC (top) and CA1 (bottom) theta power (Theta_power_change ∼ injection * block_factor + (1|mouseID)) relative to saline over time. The theta power decreases significantly in alcohol sessions compared to saline overall (MEC: χ²(1) = 447.08, *p* < 0.001; CA1: χ²(1) = 75.90, *p* < 0.001), and does not have a significant interaction with time (MEC: χ²(4) = 0.66, *p* = 0.956; CA1: χ²(2) = 0.37, *p* = 0.830). Each consecutive 5-day block exhibits a statistically significant difference between saline and alcohol session for both regions: [MEC: Block1 (β = −0.16, 95% CI [−0.18, −0.14], p < 0.001), Block2 (β = −0.15, 95% CI [−0.18, −0.12], p < 0.001), Block3 (β = −0.16, 95% CI [−0.19, −0.13], p < 0.001), Block4 (β = −0.17, 95% CI [−0.21, −0.13], p < 0.001), and Block5 (β = −0.16, 95% CI [−0.20, −0.12], p < 0.001); CA1: Block1 (β = −0.10, 95% CI [−0.14, −0.07], p < 0.001), Block2 (β = −0.09, 95% CI [−0.13, −0.06], p < 0.001), Block3 (β = −0.11, 95% CI [−0.16, −0.06], p < 0.001)] **(C)** Alcohol increases MEC (top) and CA1 (bottom) aperiodic exponents (Aperiodic_exponent_change ∼ injection * block_factor + (1|mouseID)) relative to saline over time. The alcohol sessions have significantly increased exponents compared to saline overall (MEC: χ²(1) = 292.84, *p* < 0.001; CA1: χ²(1) = 14.80, *p* < 0.001), and do not have a significant interaction with time (MEC: χ²(4) = 1.43, *p* = 0.839; CA1: χ²(2) = 0.05, *p* = 0.974). Each consecutive 5-day block exhibits a statistically significant difference between saline and alcohol session for both regions, except for the last two CA1 blocks, which demonstrate a trend: [MEC: Block1 (β = 0.13, 95% CI [0.11, 0.15], p < 0.001), Block2 (β = 0.11, 95% CI [0.09, 0.14], p < 0.001), Block3 (β = 0.13, 95% CI [0.10, 0.16], p < 0.001), Block4 (β = 0.12, 95% CI [0.08, 0.16], p < 0.001), and Block5 (β = 0.11, 95% CI [0.07, 0.15], p < 0.001); CA1: Block1 (β = 0.04, 95% CI [0.01, 0.07], p = 0.009), Block2 (β = 0.04, 95% CI [0.00, 0.08], p = 0.058), Block3 (β = 0.04, 95% CI [−0.01, 0.09], p = 0.059)] Each dot shows the LFP metric change (Post1 - Pre1) across 5 consecutive sessions. MEC: blue; CA1: violet. Solid dots show the mean; vertical lines denote sem. *p < 0.05, **p < 0.01, ***p < 0.001; n.s., not significant. We used a robust linear mixed-effects model to analyze changes in LFP metrics over time. We used pairwise comparisons with Holm correction to estimate block differences. Each 5-day block had sessions from at least 4 different mice, with corresponding sample sizes(saline/alcohol sessions; N mice): MEC: 310/295 (N = 27); CA1: 119/108 (N = 13).

**Figure S7.**
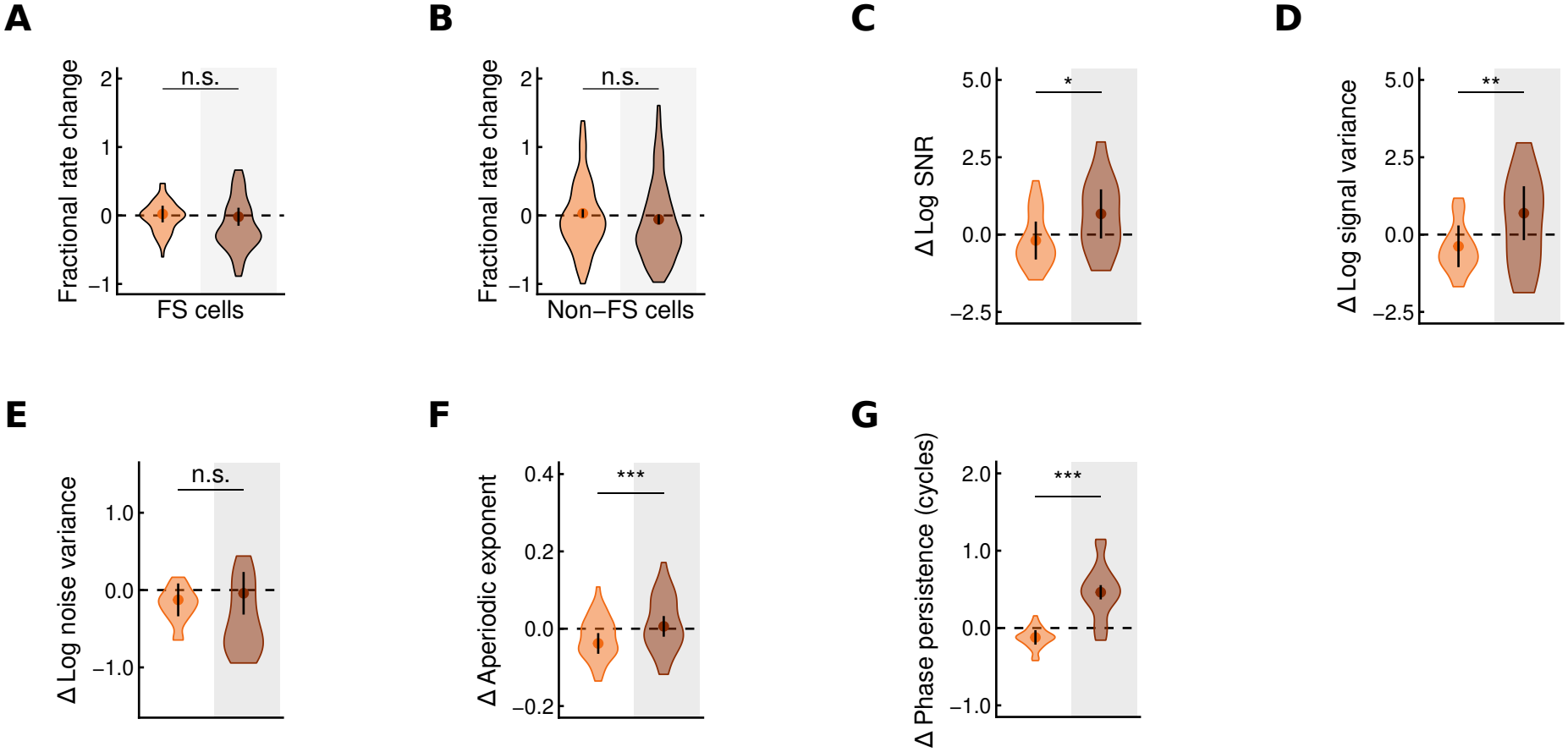
Alcohol does not alter mPFC firing rates, increases speed-coding fidelity in speed-modulated fast-spiking cells, and decreases the excitatory-inhibitory ratio, related to Figure 7. **(A), (B)** Fractional mean firing rate change (Fractional_rate_change ∼ injection + speed_change + (1|mouseID)) does not differ after alcohol relative to saline in either fast-spiking cells (**A**: β = −0.04, 95% CI [−0.16, 0.08], p =0.510) or non-fast-spiking cells (**B**: β = −0.09, 95% CI [−0.18, 0.01], p = 0.072). Sample sizes (saline/alcohol neurons; N mice): fast-spiking, 84/61 (N = 4); non-fast-spiking, 380/281 (N = 4). **(C)–(E)** In positively speed-modulated fast-spiking cells with a saturating exponential relationship between instantaneous rate and speed, variance partitioning indicates an increased signal-to-noise ratio after alcohol relative to saline, driven by increased signal rather than reduced noise (variable ∼ trial*injection + MFR + speed + (1|mouseID) + (1|uniqueID)). Log signal-to-noise ratio increases (**C**: β = 0.86, 95% CI [0.19, 1.53], p = 0.013), log signal variance increases (**D**: β = 1.07, 95% CI [0.33, 1.81], p = 0.005), and log noise variance is unchanged (**E**: β = 0.09, 95% CI [−0.15, 0.32], p = 0.469). Sample sizes (saline/alcohol neurons; N mice): 22/15 (N = 4). **(F)** The aperiodic exponent (inversely related to the E/I ratio) increases after alcohol relative to saline (β = 0.04, 95% CI [0.02, 0.07], p < 0.001). **(G)** Alcohol increases the frequency-normalized phase persistence in theta cycles in the mPFC (β = 0.58, 95% CI [0.49, 0.67], p < 0.001). Violin plots show Post1–Pre1 ((Post1–Pre1)/Pre1 for fractional rate change) distributions for saline and alcohol (light and dark orange, respectively), excluding outliers. Gray background indicates alcohol sessions. Solid dots show EMM; vertical lines on top denote 95% CI. *p < 0.05, **p < 0.01, ***p < 0.001; n.s., not significant. We used robust linear mixed-effects models throughout. LFP models **(F)–(G)** were of the form: variable ∼ trial*injection + speed + (1|session) + (1|mouseID), with corresponding sample size (saline/alcohol sessions; N mice): 42/40 (N = 4).

## Supplemental Methods

### Longitudinal analysis of fast-spiking firing rates and LFP metrics

To assess whether alcohol-induced changes in neuronal firing and local field potential oscillations evolved across repeated exposures, within-session changes over time for MEC fast-spiking neuronal firing rates and for MEC and CA1 LFP metrics (theta frequency, theta power, and aperiodic exponent) were evaluated (Figure S4B, S6). For each neuron (MEC FS) or recording session (LFP), the acute change was calculated as the value during the final 20 min of the post-injection trial (Post1) minus the baseline trial (Pre1). For each animal and injection condition, unique recording dates were ordered chronologically and grouped into consecutive 5-day recording blocks. To ensure balanced longitudinal comparisons across conditions, only blocks containing data from at least four mice in both the saline and alcohol groups were retained for modeling.

Longitudinal effects were analyzed separately for MEC FS firing rate and each region-specific LFP feature using robust linear mixed-effects models (rlmer, *robustlmm* R package). Each model included injection condition, recording block, and their interaction as fixed effects, with a random intercept for animal to account for repeated measurements within mice. Overall main effects and the injection-block interaction were tested using joint tests (joint_tests, *emmeans* R package). Within-block pairwise comparisons between alcohol and saline were evaluated using EMM (emmeans, with Holm correction). Summary trajectories are shown as mean ± SEM across neurons (MEC FS) or sessions (LFP) per block and condition.

#### Speed–rate tuning curves for MEC fast-spiking cells

Speed–rate tuning curves were computed for each MEC FS neuron during the Pre1 and Post1 trials using the speedRateTuningCurve function in the relectro R package. Instantaneous firing rates (IFRs) were calculated by binning spikes at 1 ms resolution, smoothing with a 1,000 ms SD Gaussian kernel, and integrating over 25 ms windows. Valid locomotion epochs were binned into 2 cm/s running-speed intervals from 0 to 40 cm/s, and both visualization and statistical modeling were restricted to the 16 bins spanning 0–32 cm/s to ensure reliable occupancy across animals. Population tuning curves were plotted as the mean ± SEM IFR across neurons in each speed bin (Figure S4C). Binned IFRs were analyzed using a robust linear mixed-effects model (rlmer, robustlmm package) with injection condition, trial, running speed, and their interactions as fixed effects and neuron and mouse as random intercepts.

